# Peptide–pocket concordance identifies protein targets from widespread proteomic responses to small molecules

**DOI:** 10.64898/2026.12.07.772103

**Authors:** Lang Zeng, Jiwei Wang, Lijia Tian, Jiawen Chen, Kun Wang, Yuhong Hu, Xiangming Yu, Meng Lu, Jiaxu Hong, Wenxu Hong, Feng Zhou

## Abstract

False-positive target assignments remain a major problem in proteomic screens for small-molecule binding partners. Peptide-resolved assays identify targets from response statistics alone, yet non-specific interactions also produce reproducible responses. Pocket-TID maps responsive peptides onto protein structures and scores their distance-weighted coverage of predicted binding pockets. Convergence on a pocket helps distinguish likely targets from proteins with dispersed, potentially non-specific responses. Pocket-TID recovers supported targets even where extensive non-specific interactions are documented. At metabolite concentrations reported to cause proteome-wide non-specific changes, candidates increase up to sevenfold, yet known targets remain enriched above the structural threshold. Quercetin, a promiscuous, aggregation-prone compound, elicits responses from 1,802 proteins across 17 human cell lines, of which 101 pass. Independent dose responses are 6.4-fold more frequent among THP-1 candidates above the threshold than below, and footprints from five cell lines converge on a pocket of interleukin-1 receptor-associated kinase 4 (IRAK4), with direct binding confirmed by surface plasmon resonance. Without additional experiments, kinases among single-concentration staurosporine candidates rise from 24% to 88%, comparable to a full dose series (89%). Two such screens recover 139 kinases in 18 injections, versus 140 in 67 for two dose series. Protein structure thus becomes a criterion for target identification.

## 1. Introduction

A central challenge in proteome-wide target identification is determining which proteins a small molecule binds directly. In peptide-centric stability assays, direct binding can alter local susceptibility to proteolysis. Changes in protein complexes and non-specific interactions can also produce reproducible peptide responses. Some promiscuous small molecules illustrate this difficulty. Quercetin, for example, has many reported protein interactions and can produce assay-dependent non-specific effects.^[1,2]^ Even when several peptides from one protein respond to treatment, it remains unclear whether they support binding at a particular site.

Peptide-resolved assays measure the magnitude of a response and locate it in the protein sequence. LiP-Quant incorporates dose dependence into target selection and uses responsive peptides to approximate binding regions.^[3]^ The peptide-centric local stability assay (PELSA) detects local changes through the release of peptides after brief trypsin digestion.^[4]^ Its dose-resolved extension, 2D-PELSA, follows individual regions across ligand concentrations.^[5]^ HT-PELSA extends profiling to membrane proteins and a wider range of samples.^[6]^ Could the positions of responsive regions in the folded protein also determine which proteins to select as targets?

Two proteins may yield similar numbers of responsive peptides but very different structural footprints. Peptides far apart in sequence can flank the same pocket once the protein folds. An equally extensive footprint on another protein may be dispersed across its surface. We reasoned that convergence on a pocket could help distinguish likely specific interactions within a widespread response. This spatial evidence is accessible even when the experiment measures a single compound concentration.

Here we introduce Pocket-TID, which selects candidate targets by measuring the distance-weighted coverage of predicted binding pockets by responsive peptides. In published screens, pocket coverage enriched reference targets under conditions of widespread proteomic change. Single-concentration staurosporine screens also recovered kinase counts close to those obtained with full dose series. We applied Pocket-TID to quercetin screens across 17 human cell lines. Even among proteins with many responsive peptides, dose responses in a separate THP-1 experiment were more frequent above the structural threshold. Peptides from five cell lines converged on a predicted IRAK4 pocket, and surface plasmon resonance confirmed direct binding of quercetin to the purified kinase.

## 2. Results

### 2.1. Pocket-TID uses peptide–pocket concordance to select candidate targets

Peptides from distant parts of a protein sequence can converge on the same pocket in the folded protein. We developed Pocket-TID to use this spatial relationship when selecting candidate targets of a small molecule. For each protein that responds to treatment, Pocket-TID asks how closely the measured footprint covers a predicted binding pocket (**Figure 1a**).

**Figure 1.**
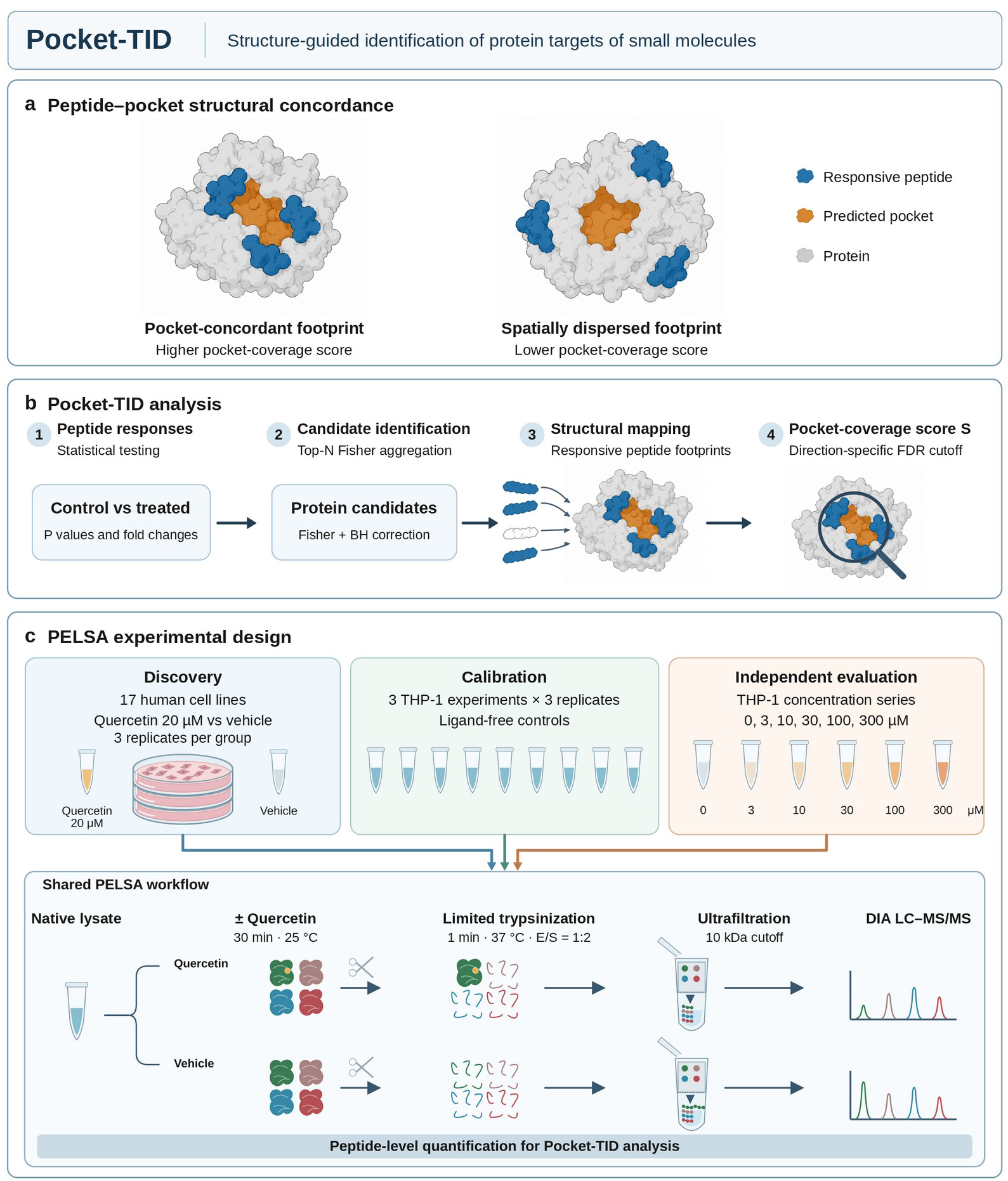
Pocket-TID uses the positions of responsive peptides to identify candidate small-molecule targets. a, Schematic of two peptide footprints on a folded protein. Responsive regions (blue) can converge on a predicted binding pocket (orange) or lie at distant sites on the surface of the protein (gray). b, Pocket-TID workflow. Fisher’s method combines peptide-level *P* values to select candidate proteins. All peptides that meet the response criteria in the direction being scored contribute to the footprint. Their distance-weighted coverage of each qualifying pocket is calculated on the protein structure. The highest pocket score gives the protein score *S*. Stabilization and destabilization are evaluated separately. c, Experimental design. Lysates from 17 human cell lines were treated with 20 µM quercetin or vehicle (three replicates per group). Three ligand-free THP-1 experiments with three replicates each provided the background calibration. A separate THP-1 series tested 0, 3, 10, 30, 100 and 300 µM quercetin. Peptides released by limited trypsin digestion were collected by ultrafiltration and quantified by data-independent acquisition LC–MS/MS.

We first identified statistical candidates by combining peptide-level P values using Fisher’s method (Figure 1b).^[7]^ We used up to four peptides per protein in the quercetin screen and two in the published data sets (Methods). We then assembled the footprint from all peptides that met the response criteria in the direction being scored. Thus, a protein selected with two or four peptides could contribute many more to the structural analysis. Overlapping peptides were merged into regions and mapped onto an AlphaFold model.^[8,9]^ P2Rank supplied candidate pockets.^[10]^ Lower-confidence P2Rank predictions were admitted when fpocket independently identified a pocket at the same location.^[11]^

For each qualifying pocket j, we calculated the distance-weighted pocket-coverage score

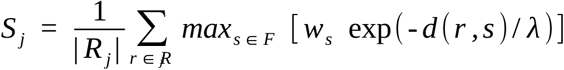

Here, R_j_ is the set of pocket-lining residues and F is the set of footprint residues. Each lining residue r receives the largest contribution from any footprint residue s. This contribution depends on the statistical weight w_s_ of the responsive region and decays with the shortest heavy-atom distance d(r,s), with λ = 6 Å. Averaging these contributions over the pocket rewards footprints close to several parts of its surface. The highest-scoring qualifying pocket gives the protein score S. We scored stabilization and destabilization separately.

We evaluated Pocket-TID using published PELSA data sets^[4–6]^ and a quercetin screen across 17 human cell lines (Figure 1c). For the latter, native lysates were treated with 20 µM quercetin or vehicle, with three replicates per condition (**Figure S1**). Limited trypsin digestion and DIA LC–MS/MS quantified changes in peptide release. Ligand-free THP-1 experiments provided the background calibration. A separate THP-1 concentration series provided an independent measure of dose dependence. For cross-cell-line footprints, each protein received peptides only from cell lines in which it met the statistical candidate criteria in the corresponding direction (**Figure S2**). Footprints were pooled across all 17 cell lines or across disease-oriented panels of cell lines (**Figure S3**).

### 2.2. Calibrated footprints map to experimentally defined binding pockets

We used ligand-free measurements to determine how often experimental variation produced a pocket-concordant footprint. Nine THP-1 samples from three experiments yielded 840 three-versus-three comparisons. Each comparison passed through the full analysis, from peptide testing to pocket scoring. At each cutoff, we divided the mean number of ligand-free calls by the number of observed calls. In THP-1, this empirical false discovery rate (FDR) first fell below 1% at S = 0.432 for stabilization and S = 0.537 for destabilization (**Figure 2a**). The comparisons shared samples, and the number of background calls varied with the distribution of experimental batches between groups (**Figure S4–S7**).

**Figure 2.**
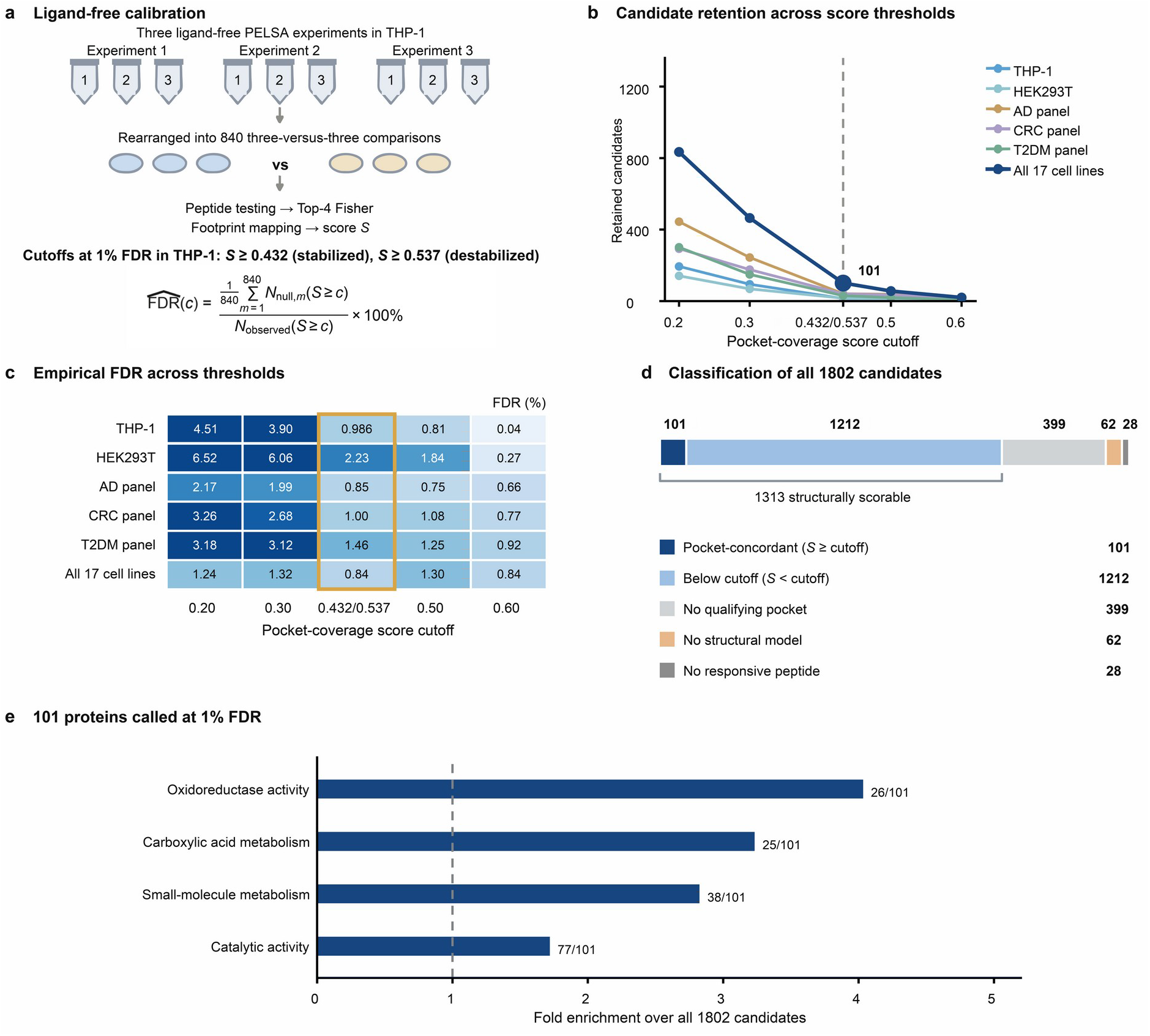
Ligand-free THP-1 comparisons calibrate pocket coverage in the quercetin screen. a, Nine ligand-free samples yielded 840 three-versus-three comparisons, each processed through peptide testing, Top-4 aggregation and pocket scoring. At cutoff c, the empirical false discovery rate (FDR) is the mean number of ligand-free calls with *S* ≥ c divided by the observed number at that cutoff. In THP-1, the first cutoffs yielding an empirical FDR below 1% were 0.432 for stabilization and 0.537 for destabilization. b, c, Number of distinct proteins retained (b) and combined empirical FDR (c) using footprints from THP-1, HEK293T, three cell-line panels or all 17 lines. The atopic dermatitis (AD), colorectal cancer (CRC) and type 2 diabetes (T2DM) panels contain six, four and three lines, respectively. The dashed line in b and outlined column in c mark the direction-specific cutoffs in a. Other positions use a common cutoff for both directions. At the selected cutoffs, 86 stabilization and 15 destabilization calls gave a combined empirical FDR of 0.84% across all 17 lines. d, Classification of 1,802 distinct statistical candidates. Of 1,313 structurally scorable proteins, 101 met the cutoff and 1,212 fell below it. Each protein is counted once. e, Gene Ontology enrichment among the 101 pocket-concordant proteins relative to all 1,802 candidates. Bars give fold enrichment, labels give annotated proteins out of 101 and the dashed line marks onefold enrichment. From top to bottom, g:SCS-adjusted *P* values from g:Profiler are 3.9 × 10^−6^, 1.4 × 10^−3^, 5.9 × 10^−6^ and 4.8 × 10^−7^.

Across the 17 cell lines, quercetin produced 1,802 distinct statistical candidates. Of the 1,313 structurally scorable proteins, 101 passed the cutoff for their direction and 1,212 scored below it (Figure 2b–d). Of the remaining candidates, 399 lacked a qualifying pocket, 62 lacked a suitable model and 28 lacked a responsive peptide for scoring. The 101 pocket-concordant proteins comprised 86 stabilization and 15 destabilization calls. Their combined empirical FDR was 0.84% under the THP-1-derived background. Seventy-seven had a catalytic activity annotation, including 26 with oxidoreductase activity (Figure 2e).

Staurosporine co-crystal structures provided an external test of pocket selection. In HeLa, 16 responsive CDK2 peptides yielded S = 0.69. All 20 residues corresponding to staurosporine contacts in the co-crystal lined the selected pocket (PDB 1AQ1).^[12]^ In K562, nine responsive PAK4 peptides yielded S = 0.58, and the selected pocket contained all 21 corresponding contact residues (PDB 5VED, **Figure 3a,b**).^[13]^ In the quercetin screen, eight GSK3B regions from 16 cell lines covered the selected pocket, with residues 61–74 responding in 15 lines (Figure 3c and **Figure S8**).

**Figure 3.**
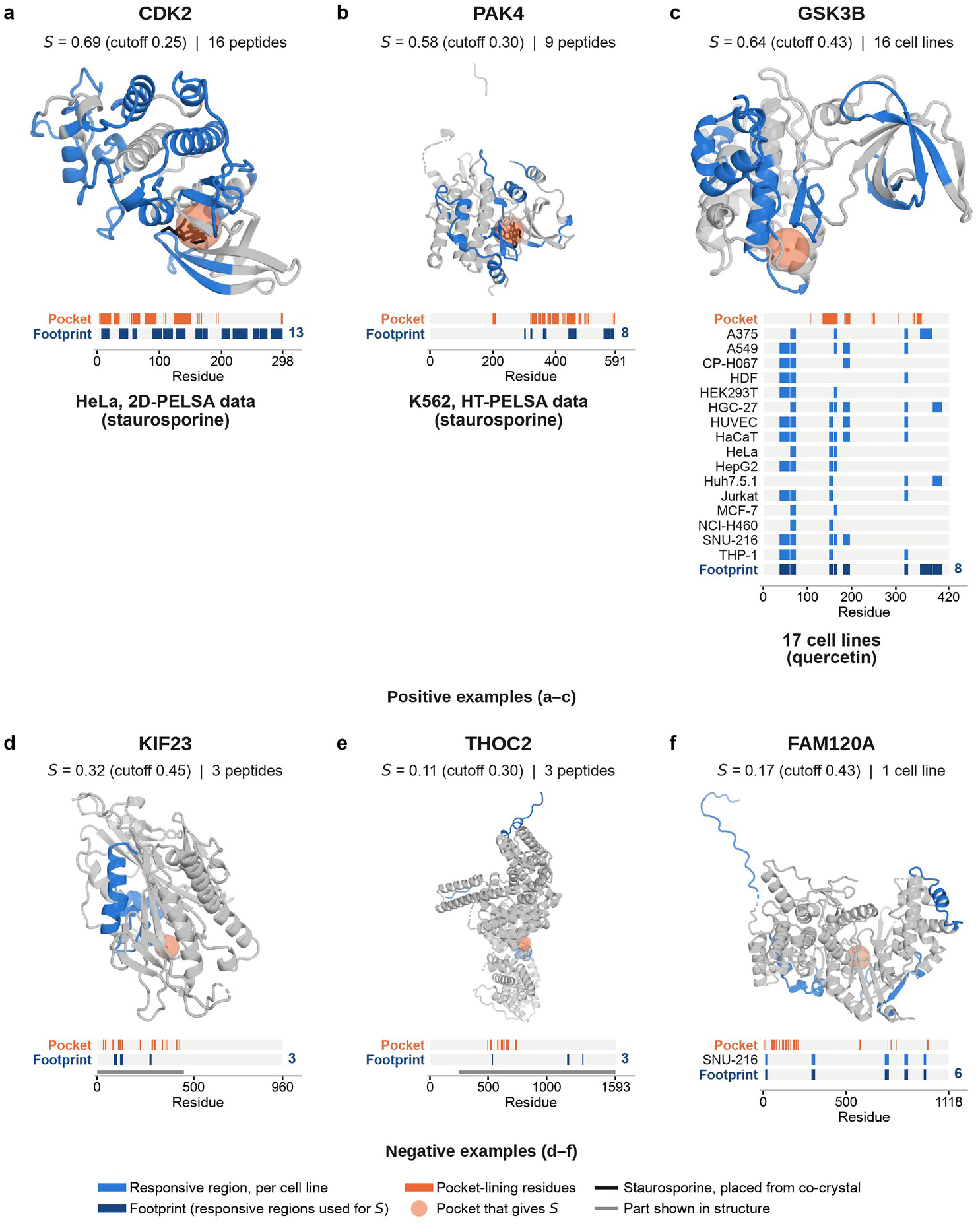
Staurosporine and quercetin footprints show how responsive peptides cover a binding pocket. a, b, Footprints of CDK2 in HeLa (a, 2D-PELSA) and PAK4 in K562 (b, HT-PELSA) after treatment with 20 µM staurosporine. The selected pockets contain all 20 CDK2 and all 21 PAK4 residues within 4.5 Å of staurosporine after superposition of the co-crystal structures (black sticks, PDB 1AQ1 and 5VED, respectively). c, Eight quercetin-responsive regions from 16 cell lines form the GSK3B footprint (*S* = 0.64). Residues 61–74 responded in 15 lines. d–f, Examples below the corresponding score cutoffs. KIF23 had a destabilization footprint in HeLa (d). Two of the three THOC2 regions in K562 lay outside residues 484–745, the interval containing the scored pocket (e). All six FAM120A regions came from SNU-216 (f). Blue marks responsive regions on each AlphaFold model, and the orange sphere marks the pocket selected by *S*. Sequence tracks show pocket-lining residues (orange), the scored footprint (dark blue) and individual cell lines where applicable. Numbers at right give the number of footprint regions. Residues with pLDDT < 55 were omitted unless part of the footprint. Gray bars mark the displayed model intervals for KIF23 (1–450) and THOC2 (250– 1593).

KIF23 and THOC2 had responsive peptides in the staurosporine data but scored below their respective thresholds (Figure 3d,e). The quercetin screen showed how similar numbers of responsive regions could produce different footprints. Five HINT1 regions placed a footprint residue within 6 Å of 98% of the selected pocket’s lining residues (S = 0.62). Six FAM120A regions covered only 21% by the same measure (S = 0.17; Figure 3f and Figure S8). Among selected proteins evaluable by randomization, observed footprints generally scored higher than randomly placed tryptic peptides of the same number and with the same weights (**Figure S9 and S10**). We next examined whether these spatial differences were associated with independent evidence for the candidate proteins.

### 2.3. Pocket concordance distinguishes supported candidates amid widespread proteomic responses

We examined α-ketoglutarate (α-KG) and R-2-hydroxyglutarate (R-2HG) at 10 mM, a concentration at which the original PELSA study reported widespread non-specific proteomic changes.^[4]^ Raising α-KG from 2 to 10 mM increased the number of HeLa candidates with at least four footprint peptides from 15 to 102. The number in the published α-KG reference set rose only from 13 to 20. In Jurkat, the corresponding candidate count rose from 16 to 88, and reference targets increased from nine to eleven (**Figure 4a**). R-2HG likewise produced additional multi-peptide candidates when raised from 5 to 10 mM (Figure 4b).

**Figure 4.**
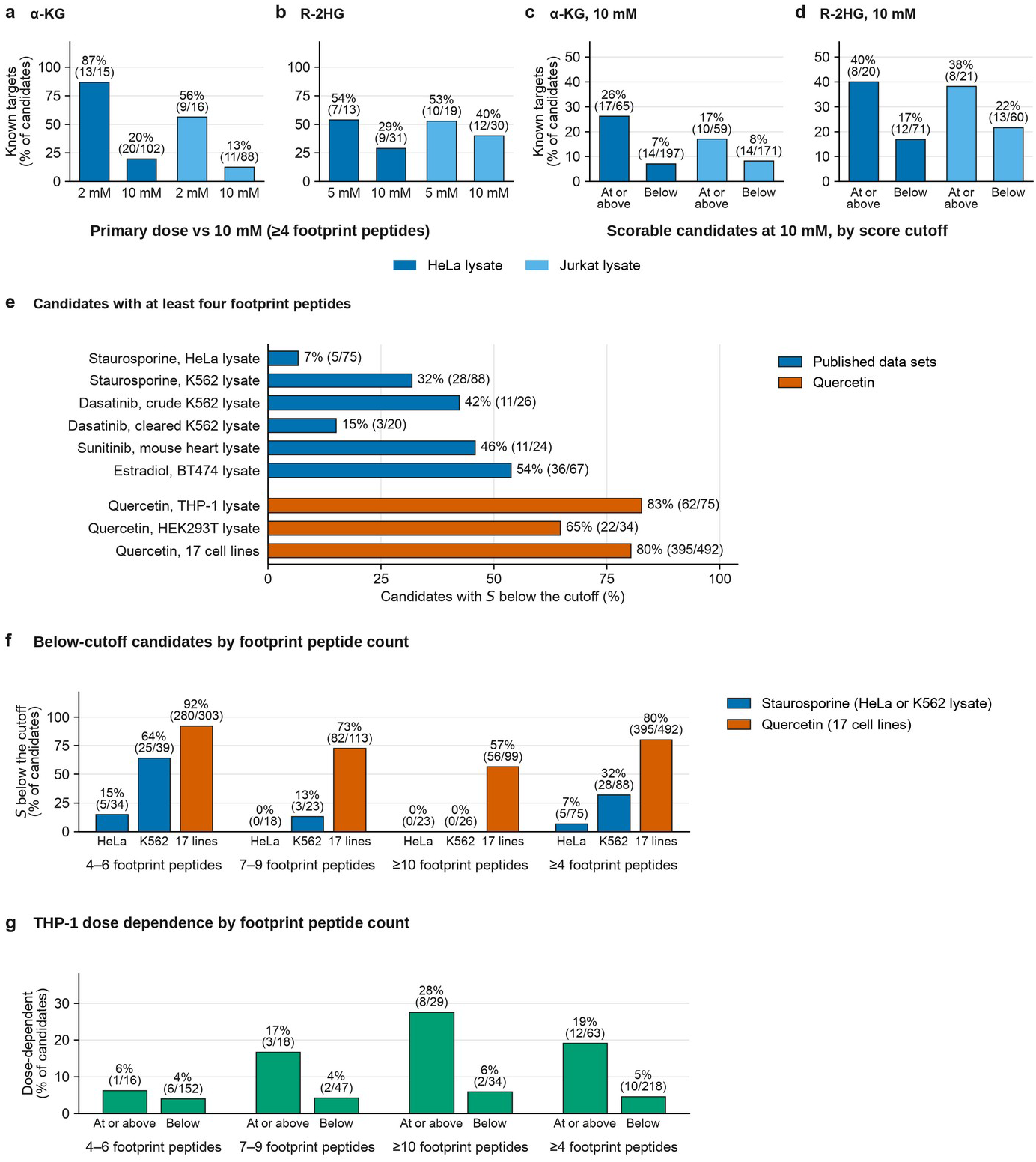
Pocket coverage distinguishes supported candidates amid widespread peptide responses. a, b, Percentage of candidates with at least four footprint peptides that belong to the published set of known α-ketoglutarate (α-KG) targets. HeLa (dark blue) and Jurkat (light blue) lysates were treated with 2 or 10 mM α-KG (a) or 5 or 10 mM R-2-hydroxyglutarate (R-2HG, b). Both metabolites were evaluated against the same 114 known-target accessions. c, d, Known-target percentages among all scorable candidates at 10 mM α-KG (c) or R-2HG (d), grouped by *S*. Throughout the figure, the quercetin cutoffs were applied to every data set (*S* ≥ 0.432 for stabilization and *S* ≥ 0.537 for destabilization). Parentheses give the numerator and denominator for each percentage. e, Percentage of candidates with at least four footprint peptides that fell below the cutoff in six published data sets (blue) and the quercetin screen (orange). Quercetin footprints were scored in THP-1 alone, in HEK293T alone and across all contributing lines. f, Percentages below the cutoff for staurosporine and quercetin, grouped by footprint size. The last group pools all candidates with at least four footprint peptides. g, Percentage of quercetin candidates with a matching dose response in the independent THP-1 series. Each pair compares candidates at or above the cutoff with those below it. Among proteins with at least ten footprint peptides, 8 of 29 above the cutoff (28%) and 2 of 34 below the cutoff (6%) showed a dose response. The final pair pools the three peptide-count groups. Counts are per protein within each group and include both response directions.

To compare the structural footprints on a common scale, we applied the two direction-specific cutoffs from the quercetin screen to all data sets in Figure 4. Among all scorable candidates at 10 mM α-KG, reference proteins accounted for 26% above threshold and 7% below it in HeLa, and 17% and 8% in Jurkat. For R-2HG, the corresponding proportions were 40% and 17% in HeLa, and 38% and 22% in Jurkat (Figure 4c,d). Both metabolites were evaluated against the original study’s reference set of 114 α-KG target accessions.^[4]^

Quercetin frequently produced extensive peptide responses with limited pocket coverage. Among proteins with at least four footprint peptides, 395 of 492 (80%) scored below threshold in the pooled quercetin screen, compared with 5 of 75 (7%) and 28 of 88 (32%) in the HeLa and K562 staurosporine screens (Figure 4e). This difference persisted among proteins with at least ten responsive peptides. In that stratum, 56 of 99 quercetin candidates remained below threshold, whereas all 23 HeLa and all 26 K562 staurosporine candidates met it (Figure 4f).

The independent THP-1 dose series allowed us to test whether the location of these quercetin responses was informative. Of the candidates from any of the 17 lines quantified in that series, 281 had at least four footprint peptides. A dose response in the corresponding direction was observed for 12 of 63 above threshold (19%) and 10 of 218 below it (5%). The difference was small in the four-to-six-peptide stratum (1/16 versus 6/152). Among proteins with at least ten footprint peptides, 8 of 29 above threshold showed a dose response, compared with 2 of 34 below it (28% versus 6%, Figure 4g). Thus, where quercetin elicited many peptide responses, their spatial agreement with a pocket helped identify candidates more likely to have independent dose support.

### 2.4. Single-concentration screens recover kinase candidates across cellular backgrounds

We next asked how many staurosporine-responsive kinases could be recovered from one concentration in the published HeLa 2D-PELSA and K562 HT-PELSA experiments.^[5,6]^ For these comparisons we calibrated S separately for each data set and direction (**Figure 5a–f**). At 20 µM, counting both stabilization and destabilization, Pocket-TID identified 97 kinases among 116 HeLa candidates and 101 among 126 K562 candidates. The corresponding full concentration series identified 102 and 105 kinases (Figure 5a,b,d,e).

**Figure 5.**
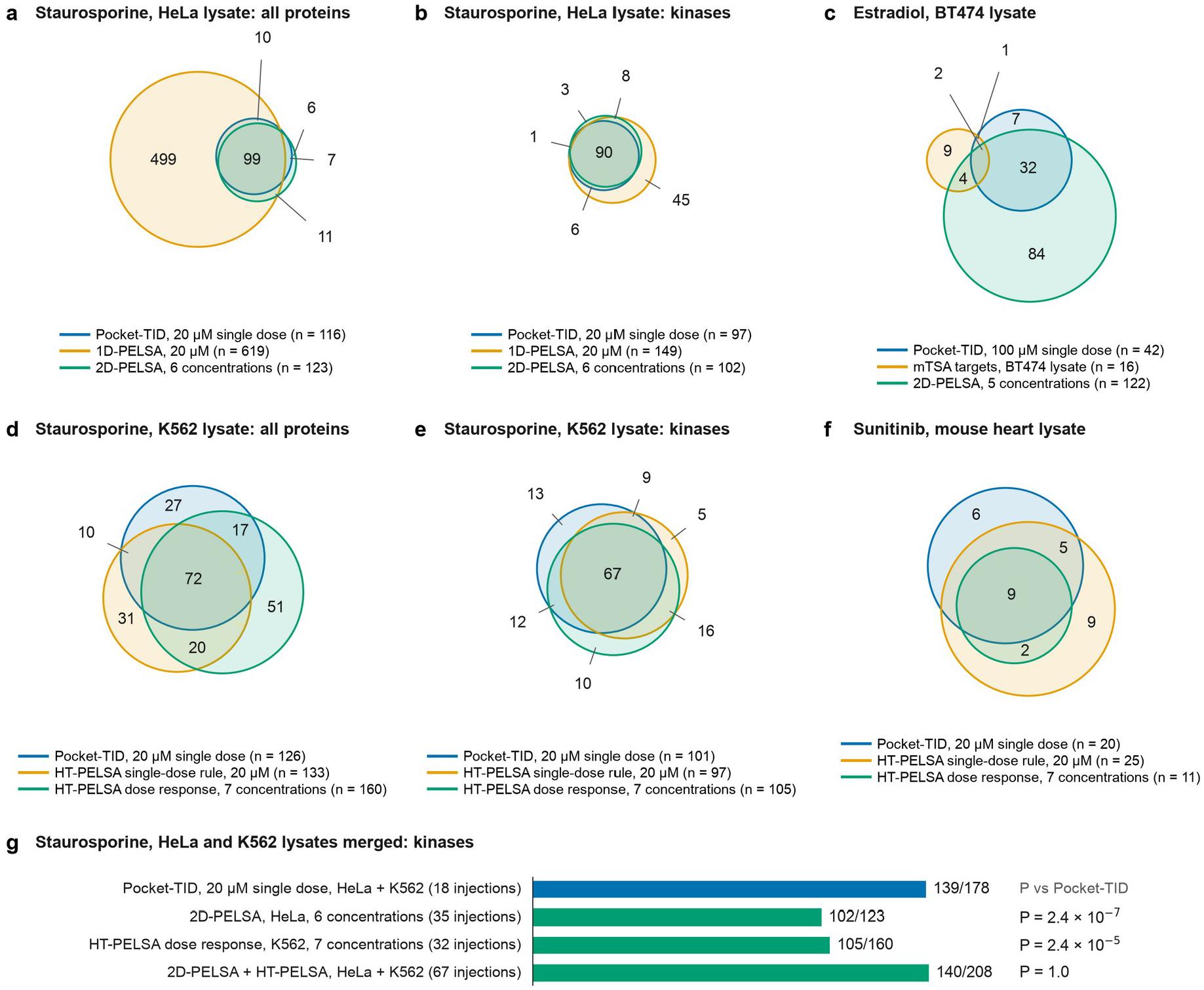
Two single-concentration staurosporine screens recover nearly as many kinases as two full dose series. a, b, Overlap of Pocket-TID calls, published 1D-PELSA calls at 20 µM and full 2D-PELSA dose-series calls for staurosporine in HeLa lysate. Diagrams show all proteins (a) and kinases (b). c, Overlap of Pocket-TID calls at 100 µM estradiol, full 2D-PELSA dose-series calls and the 16 estradiol targets identified in BT474 lysate by matrix thermal shift assay (mTSA). d–f, Overlap of Pocket-TID calls, calls from the HT-PELSA single-dose rule at 20 µM and full HT-PELSA dose-series calls for staurosporine in K562 lysate (d, all proteins, and e, kinases) and sunitinib in mouse heart lysate (f). Both compounds were tested at 20 µM for the single-concentration analyses. Circle areas scale with list size within each data set. Numbers give the exact overlaps. g, Distinct kinases recovered after merging the HeLa and K562 single-concentration lists. Pocket-TID recovered 139 kinases among 178 proteins in 18 screening injections. The combined full dose series recovered 140 among 208 proteins in 67 injections. Injection counts include vehicle and exclude background-calibration injections. Two-sided exact sign tests compared kinases unique to the merged Pocket-TID list or to each dose-series comparator (45 versus 8 for HeLa, 49 versus 15 for K562 and 18 versus 19 for the merged series).

The lists overlapped extensively, but each approach recovered interactions missed by the other (**Table S1–S3**). Comparisons with estradiol in BT474 lysate^[5]^ and sunitinib in mouse heart lysate^[6]^ likewise yielded overlapping and method-specific candidates (Figure 5c,f and **Figure S11**). We return to these method-specific proteins below.

Pooling the two cellular backgrounds gave 139 distinct kinases among 178 candidates from 18 single-concentration screening injections. The two complete dose series together yielded 140 kinases among 208 candidates from 67 injections (Figure 5g). Injection counts include vehicle samples and exclude background calibration. We also reduced each cell line to three treated and three vehicle samples. Across all 1,600 pairs of subsets, the two lines together recovered a median of 108 kinases from 12 screening injections, exceeding the 102 or 105 recovered by either full series alone (**Figure S12**).

Peptide-count strata showed where structural selection contributed to kinase enrichment (**Figure S13a–c**). In K562, among proteins with exactly two responsive peptides, 8 of 10 above threshold were kinases, compared with 10 of 37 below it. For proteins with exactly three, the counts were 13 of 16 and 4 of 13 (Figure S13b). The distinction was less consistent in the estradiol and R-2HG data sets, where several strata had few reference targets or few candidates (Figure S13).

### 2.5. Structural selection enriches reference-supported candidates across six compounds

We evaluated the fraction of reference-supported proteins in ten single-concentration data sets spanning six compounds. For this comparison, the published 1D-PELSA rule^[4,5]^ and Pocket-TID were applied to the same samples, and only stabilization calls were counted. The reference sets comprised kinases, estradiol targets identified by matrix thermal shift assay (mTSA),^[5]^ or the published α-KG target set.^[4]^ Pocket-TID increased the reference-supported fraction in all ten data sets (**Figure 6a–j**).

**Figure 6.**
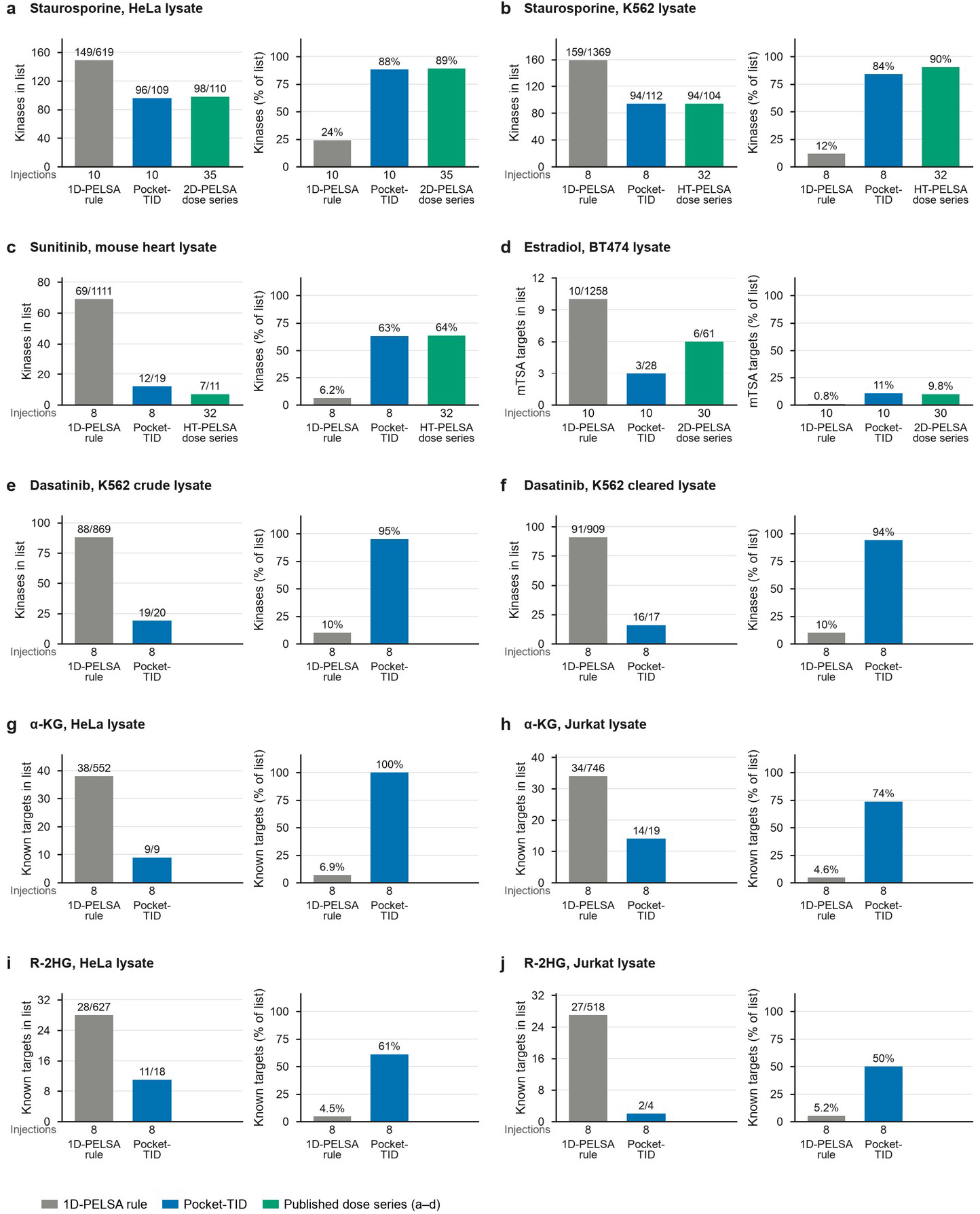
Pocket coverage enriches validated proteins across ten single-concentration screens. a–d, Validated proteins among stabilization calls from the 1D-PELSA rule (gray), Pocket-TID (blue) and the published dose series (green). Comparisons used 20 µM staurosporine in HeLa (a) and K562 (b), 20 µM sunitinib in mouse heart (c) and 100 µM estradiol in BT474 (d). Validation sets comprise kinases for a–c and lysate mTSA targets for d. e, f, Kinases identified at 5 µM dasatinib in crude (e) and cleared (f) K562 lysates. g–j, Known α-KG targets identified after treatment with 2 mM α-KG in HeLa (g) and Jurkat (h) or 5 mM R-2HG in HeLa (i) and Jurkat (j). In each panel, the left plot shows the number of validated proteins, with labels giving validated proteins/listed proteins. The right plot shows the percentage of each list in the validation set. The two single-concentration analyses used identical samples (five replicates per group for 2D-PELSA, four for the other data sets). The 1D rule required the lowest-*P* peptide to have *P* < 0.05 and log_2_ fold change < −0.3. Pocket-TID applied the stabilization score cutoff at <1% empirical FDR after Top-2 aggregation. Dasatinib used the K562 staurosporine calibration. Screening injections beneath the bars include vehicle and exclude calibration.

In HeLa, kinases accounted for 149 of 619 candidates under the 1D rule (24%), 96 of 109 with Pocket-TID (88%) and 98 of 110 in the full 2D-PELSA series (89%). In K562, the corresponding fractions were 159/1,369 (12%), 94/112 (84%) and 94/104 (90%) (Figure 6a,b). For dasatinib, the kinase fraction rose from 10% with the 1D rule to 95% and 94% with Pocket-TID in crude and cleared K562 lysates, respectively (Figure 6e,f).^[6]^ The four metabolite comparisons also showed reference enrichment, although the number of retained proteins varied (Figure 6g–j).

Similar reference fractions could accompany different absolute recoveries. In mouse heart lysate treated with sunitinib, Pocket-TID recovered 12 kinases among 19 candidates, compared with seven among 11 in the full series. In BT474 lysate treated with estradiol, Pocket-TID recovered three mTSA targets among 28 candidates, compared with six among 61 in the full series (Figure 6c,d). As a separate control, we ranked scorable proteins by their most significant responsive peptide and calibrated both lists to the same empirical FDR criterion. Pocket-TID recovered more reference proteins in nine of ten comparisons when both directions were counted (**Figure S14**).

### 2.6. Complementary footprints across cell lines strengthen support for quercetin targets

To isolate the contribution of additional cell lines, we held the quercetin candidate set and dose–response labels fixed and varied only the source of the footprint. The comparison comprised 214 scorable THP-1 candidates quantified in the independent THP-1 series, of which 16 were dose-dependent. Across all 2,525 proteins quantified in that series, 48 met the dose–response criterion (**Figure S15**).^[14]^ Each concentration was measured once. The proteome-wide spread of responses changed little from 3 to 30 µM and broadened at 100 and 300 µM (**Figure S16**).

THP-1 footprints alone placed 13 of the 214 candidates above threshold, including five with dose support. A six-line panel selected on the basis of disease-protein coverage yielded 19, including six with dose support. Pooling all 17 lines yielded 36, including nine with dose support (**Figure 7a,b** and Figure S3). With this pooled footprint, dose responses were 6.4-fold more frequent above the threshold than below it (9/36, 25.0%, versus 7/178, 3.9%). The 36 proteins represent the portion of the 101 pocket-concordant proteins that also met the THP-1 candidate and quantification criteria. Within stabilization candidates, peptide-count strata provided a further comparison of dose support (**Figure S17**).

**Figure 7.**
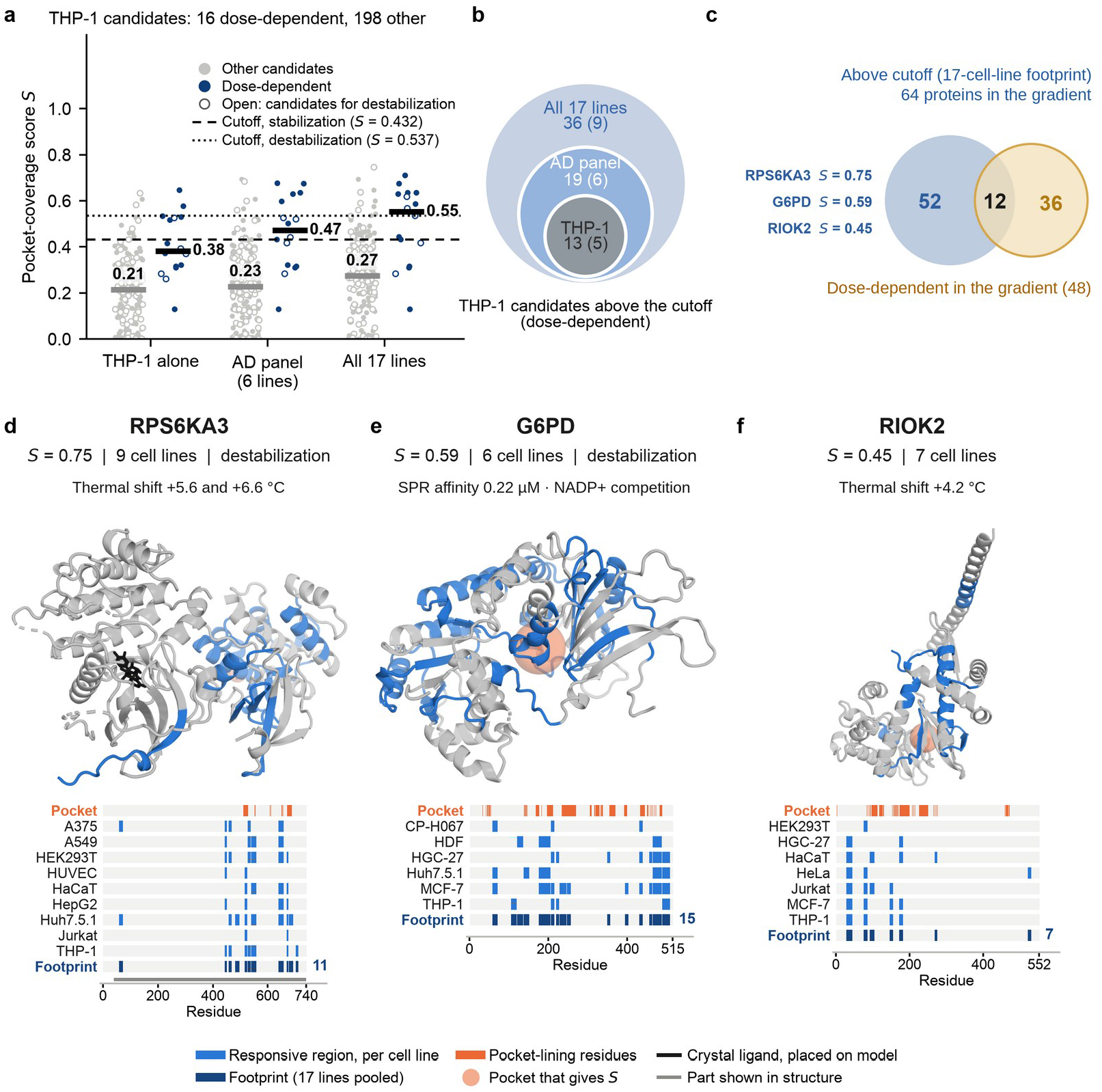
Pooling peptide footprints across cell lines increases support for quercetin candidates. a, Scores for a fixed cohort of 214 scorable THP-1 candidates quantified in the independent THP-1 concentration series. Footprints used THP-1 alone, the six-line atopic dermatitis panel or all 17 lines. Blue marks 16 proteins with a dose response in the direction of the screen call and gray the other 198. Open circles denote destabilization. Horizontal bars show medians. Dashed and dotted lines mark the stabilization (0.432) and destabilization (0.537) cutoffs. b, Thirteen, 19 and 36 of the 214 candidates reached the cutoff with the three footprint sources, respectively. Parentheses indicate the candidates with dose support (5, 6 and 9). c, Of the 101 pocket-concordant proteins across the full screen, 64 were quantified in the independent THP-1 series. Twelve of these 64 were among the 48 dose-dependent proteins. CurveCurator assessed dose dependence across 0–300 µM quercetin (one sample per concentration). d–f, Footprints of three pocket-concordant candidates outside the dose-response set. In published cell-free assays,^[17,19,20]^ quercetin raised the melting temperatures of two RPS6KA3 (RSK2) constructs by 5.6 and 6.6 °C (d), bound purified human G6PD with a dissociation constant of 0.22 µM (e) and raised the melting temperature of RIOK2 by 4.2 °C (f). Blue shows responsive regions and orange the scored pocket and its lining residues. Individual-line and pooled footprints are mapped below each model. RPS6KA3 and G6PD were scored for destabilization. Black sticks in d show quercitrin from PDB 8EQ5 in the N-terminal domain, 54 Å from the scored C-terminal pocket. The gray bar marks the displayed model interval for RPS6KA3 (40–740).

An independent thermal profiling study in intact HEK293T cells provided a second test of structural selection.^[15]^ Among 484 scorable stabilization candidates quantified in both studies, 5 of 65 above the structural threshold were reported to be thermally stabilized by quercetin, compared with 9 of 419 below it (7.7% versus 2.1%, two-sided Fisher’s exact P = 0.028). CBR1 and GSK3A were among the five and had received further experimental validation in that study (**Table S4**).

### 2.7. Pocket-TID recovers supported targets outside dose–response lists

We next examined the proteins that Pocket-TID and the dose–response analyses did not share. Relative to the published dose-series lists, the single-concentration analysis added 10 proteins in HeLa and 37 in K562 (Figure 5a,d). Five and 17 of them, respectively, had a staurosporine co-crystal structure or a recorded binding measurement.^[16,17]^ These proteins responded at 20 µM but did not satisfy the published curve criteria. In HeLa, seven of the ten had one ligand-responsive peptide where two were required. In K562, 32 of the 37 met the criteria in fewer than three of the four replicates (Table S2). STK17A and LATS1, for example, have reported staurosporine dissociation constants of 14 and 42 nM (Figure S11a,c).^[18]^ The dose series in turn contained 17 and 71 proteins absent from the Pocket-TID lists, of which 9 and 24 had such evidence (Table S2 and S3).

The same pattern held when the two cell lines were combined. The merged single-concentration list contained 45 kinases absent from the HeLa dose series and 49 absent from the K562 series, which in turn contained 8 and 15 kinases absent from the merged list (two-sided exact sign test, P = 2.4 × 10^−7^ and 2.4 × 10^−5^). Against the two series combined, the lists shared 121 kinases, with 18 unique to Pocket-TID and 19 unique to the dose series (Figure 5g). For sunitinib, 9 of the 11 dose-series proteins were also in the Pocket-TID list, which contained 11 further proteins (Figure 5f). Among them was Prkaa1, whose human orthologue has a reported sunitinib dissociation constant of 19 nM (Figure S11d).^[18]^ For estradiol, the dose series recovered more mTSA targets (six versus three), but CPNE1 was identified only at the single concentration (Figure 5c and Figure S11b).

The quercetin screen allowed the same comparison with our own concentration series. Of the 101 pocket-concordant proteins in the full screen, 64 were quantified in the THP-1 series.

Twelve were among its 48 dose-dependent proteins and 52 fell below its dose–response criterion, while 36 dose-dependent proteins were not in the pocket-concordant list (Figure 7c). The 52 included proteins with published biochemical support (Figure 7d–f). G6PD scored 0.59 from six cell lines. Published surface plasmon resonance (SPR) measurements showed that quercetin bound purified human G6PD with a dissociation constant of 0.22 µM, and microscale thermophoresis showed competition with NADP^+^ (Figure 7e).^[19]^ Quercetin increased the melting temperatures of two RPS6KA3 kinase-domain constructs by 5.6 and 6.6 °C and that of RIOK2 by 4.2 °C in published cell-free assays (Figure 7d,f).^[17,20]^ These measurements support interactions with the proteins while leaving the precise quercetin-binding sites open. IRAK4 was also among the 52.

### 2.8. A cross-cell-line footprint identifies IRAK4 as a quercetin-binding protein

We selected IRAK4 for direct binding measurements on the basis of its pooled quercetin footprint. Earlier work had implicated IRAK4 through docking and cellular signaling experiments.^[21]^ In our screen, A549, HaCaT, HGC-27, MCF-7 and THP-1 lysates contributed eight distinct responsive regions. The pooled footprint yielded S = 0.58 and placed a responsive residue within 6 Å of 94% of the residues lining the selected pocket (**Figure 8a,b**). Docking quercetin into the IRAK4 kinase structure yielded a predicted pose in this pocket (Figure 8c).

**Figure 8.**
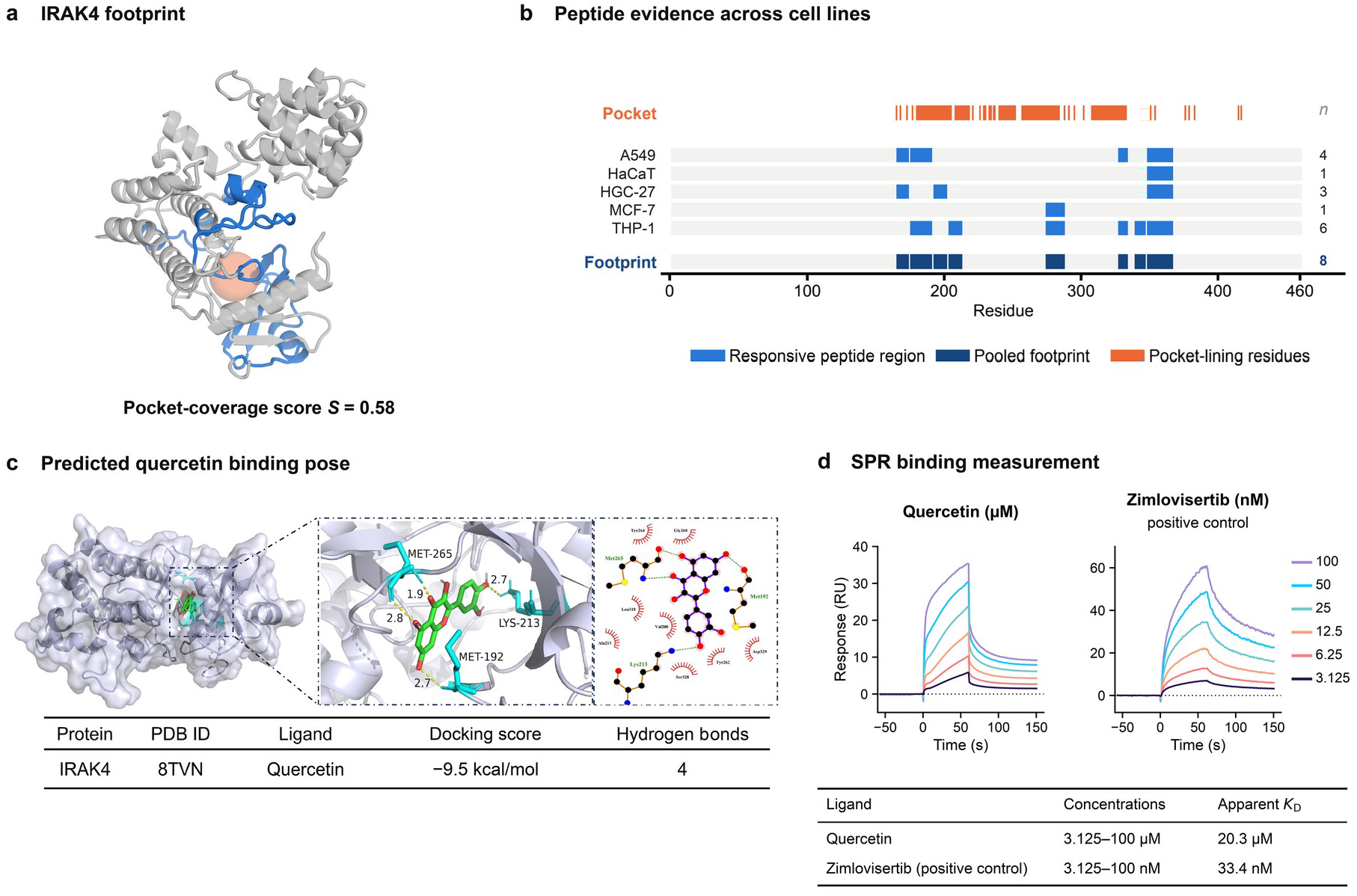
A footprint from five cell lines identifies IRAK4 as a quercetin-binding protein. a, Pooled quercetin-responsive regions (blue) on the IRAK4 AlphaFold model. A footprint residue lies within 6 Å of 94% of residues lining the selected pocket (orange, *S* = 0.58). b, IRAK4 sequence tracks for A549, HaCaT, HGC-27, MCF-7 and THP-1. The pooled footprint comprises eight distinct regions (dark blue). Orange marks pocket-lining residues. Numbers at right give region counts. c, Predicted quercetin pose in the IRAK4 kinase structure (PDB 8TVN). The enlarged view and LigPlot+ diagram show predicted ligand contacts. d, Surface plasmon resonance sensorgrams for quercetin (3.125–100 µM) and the positive-control inhibitor zimlovisertib (3.125–100 nM) over immobilized IRAK4. Each ligand was measured in one concentration series. A 1:1 binding isotherm fitted to the mean response at 55–60 s gave apparent dissociation constants of 20.3 µM for quercetin and 33.4 nM for zimlovisertib.

Quercetin bound purified IRAK4 in an SPR concentration series spanning 3.125–100 µM. Fitting the late-association responses to a single-site binding isotherm gave an apparent dissociation constant of 20.3 µM. The IRAK4 inhibitor zimlovisertib,^[22]^ measured as a positive control, gave an apparent dissociation constant of 33.4 nM (Figure 8d). Thus, peptide responses collected across five cellular backgrounds identified an interaction that could be measured directly with the purified protein.

## 3. Discussion

The positions of responsive peptides help distinguish likely specific binding from the widespread changes that a small molecule can produce in a proteome. Peptide-resolved assays can localize a response once a protein has been identified as a candidate.^[3,4]^ Pocket-TID uses that spatial information earlier, when deciding which proteins to pursue. The value of this distinction was evident at high metabolite concentrations. At 10 mM α-ketoglutarate, the number of proteins with multiple responsive peptides rose sharply, yet relatively few additional reference targets were recovered. Reference targets were more frequent among candidates whose footprints covered a predicted pocket (Figure 4a–d). Quercetin provided a more stringent test of the role of peptide location. Even among proteins with at least ten responsive peptides, 56 of 99 quercetin candidates fell below the structural threshold. All 23 HeLa and all 26 K562 staurosporine candidates in the same peptide-count range met it.

Among the quercetin candidates in this range that could be assessed independently, 8 of 29 above threshold showed a dose response, compared with 2 of 34 below it (Figure 4f,g). Thus, even an extensive peptide response carried more evidence for engagement when it converged on a plausible pocket. Structural selection allowed a single-concentration screen to approach the kinase recovery of a full staurosporine dose series. In HeLa, Pocket-TID recovered 96 kinases, which accounted for 88% of its stabilization candidates. The full 2D-PELSA series recovered 98 kinases at 89%. In K562, the single-concentration analysis and the full HT-PELSA series each recovered 94 kinases (Figure 6a,b). These comparisons used measurements already present in the published data sets. Across six compounds, structural selection increased the proportion of reference-supported candidates in all ten single-concentration comparisons. Absolute recovery depended on the compound. For estradiol, for example, the single-concentration and dose-series lists contained similar proportions of targets supported by an independent thermal shift assay, but recovered three and six such targets, respectively (Figure 6d). Each approach also recovered proteins with independent binding evidence that the other missed, such as STK17A in HeLa and LATS1 in K562, which have nanomolar staurosporine dissociation constants but did not meet the published dose–response criteria (Figure S11 and Table S1–S3).^[18]^ A single concentration can therefore support target prioritization even when a full series remains valuable for recovering additional interactions and estimating apparent EC_50_ values.

The lower measurement requirement makes it practical to sample complementary regions of a protein across cellular backgrounds. Two single-concentration staurosporine screens yielded 139 distinct kinase candidates from 18 screening injections. The two full series together yielded 140 from 67 screening injections, excluding background calibration in both counts (Figure 5g). The quercetin experiment showed what an additional cellular background can contribute. Within a fixed cohort of 214 THP-1 candidates, footprints from THP-1 alone gave structural support to five proteins with an independent dose response. This increased to six with a six-line panel and nine with all 17 lines (Figure 7a,b). G6PD and IRAK4 illustrate how a pocket-concordant footprint can change the choice of protein for a binding experiment. G6PD fell below the dose–response criterion in our THP-1 series, yet peptides from six cell lines supported a pocket with a score of 0.59 (Figure 7e).

Independent measurements showed that quercetin binds purified human G6PD with a dissociation constant of 0.22 µM and competes with NADP^+^ binding.^[19]^ In this case, the structural criterion retained a biochemically established interaction that our dose filter would have missed. For IRAK4, the footprint guided a new measurement. Earlier work had implicated IRAK4 through docking and cellular signaling experiments.^[21]^ In our screen, five cell lines contributed eight responsive regions that together covered 94% of the residues lining the selected pocket. We therefore tested purified IRAK4 and measured direct quercetin binding by surface plasmon resonance, with an apparent dissociation constant of 20.3 µM (Figure 8). Like G6PD, IRAK4 had fallen below the dose–response criterion in the THP-1 series. The footprint identified a pocket that can now be tested for its contribution to binding.

Pocket-TID makes the spatial relationship between responsive peptides and binding pockets a criterion for small-molecule target identification. When a compound perturbs many proteins, convergence of peptide responses on a predicted pocket helps distinguish plausible specific interactions from nonspecific background. Existing peptide-resolved screens can therefore be revisited for overlooked targets without additional experiments. For new screens, single-concentration measurements make it practical to sample more cell types and combine their complementary peptide footprints. This broadens target coverage while retaining a structural rationale for each candidate. Applied across tissues, this approach could guide experiments to determine which protein interactions underlie a drug’s desired effects and which contribute to its off-target activity.

## 4. Methods

### 4.1. Cell culture

Seventeen human cell lines were used: THP-1, Jurkat, HDF, HUVEC, HaCaT, HEK293T, A375, A549, NCI-H460, CP-H067, HepG2, Huh7.5.1, HGC-27, SNU-216, MCF-7, RKO and HeLa. Cells were maintained in the recommended basal media supplemented with 10% fetal bovine serum and 1% penicillin–streptomycin at 37 °C with 5% CO_2_.

### 4.2. Lysate preparation and ligand incubation

Approximately 3 × 10^6^ cells were resuspended in 1 mL ice-cold phosphate-buffered saline (PBS) containing 1× cOmplete protease inhibitor cocktail, centrifuged at 300 × g for 5 min and resuspended in 1 mL of the same buffer. Cells were lysed on ice by probe sonication at 10% amplitude (1 s on, 9 s off; 6–10 s of total sonication). Lysates were quantified by bicinchoninic acid assay and adjusted to 1 mg mL^−1^. For each reaction, 50 µL of lysate was mixed with 1 µL of quercetin stock to a final concentration of 20 µM; vehicle controls received the same volume of dimethyl sulfoxide (DMSO). Samples were incubated for 30 min at 25 °C. Each cell line was analyzed with three replicates per condition.

### 4.3. Limited proteolysis and peptide cleanup

Limited proteolysis followed the PELSA workflow.^[4]^ Trypsin was added at an enzyme-to-substrate mass ratio of 1:2, and digestion was performed for 1 min at 37 °C with shaking at 1000 rpm and quenched with 168 µL of 8 M guanidine hydrochloride (approximately 6 M final). Tris(2-carboxyethyl)phosphine was added to 10 mM for 30 min at 37 °C, followed by cysteine blocking with 10 mM methyl methanethiosulfonate for 30 min at 37 °C. Quenched samples were transferred to 10 kDa molecular-weight-cutoff filters (Vivaspin 500) and centrifuged at 14,000 × g for 1 h. The membrane was washed with 200 µL of 60 mM HEPES (pH 8.2) and centrifuged again under the same conditions. Flow-through fractions were combined, acidified with 2 µL of formic acid, desalted on C18 cartridges, eluted with 50% acetonitrile/0.1% formic acid, dried at 45 °C and reconstituted in 2.5% acetonitrile/0.1% formic acid. Peptide concentrations were measured by NanoDrop spectrophotometry.

### 4.4. LC–MS/MS analysis

Peptides (2 µg per sample) were analyzed on an Easy-nLC 1200 system coupled to an Orbitrap Exploris 480 mass spectrometer. Peptides were separated on a MonoBis capillary column (75 µm × 30 cm) at 200 nL min^−1^ with mobile phase A (0.1% formic acid in water) and mobile phase B (80% acetonitrile, 20% water, 0.1% formic acid), using a gradient of 5–20% B over 0–64 min, 20–50% B over 64–80 min and 50–95% B over 80–81 min, followed by 95% B for 7 min. Data were acquired in DIA mode. Full MS scans covered m/z 400–1200 at a resolution of 120,000 with an automatic gain control (AGC) target of 300% and a maximum injection time of 30 ms. Sixty DIA isolation windows with 1 Da overlap were acquired at a resolution of 30,000 with an AGC target of 1000%, a maximum injection time of 50 ms and a normalized collision energy of 29%.

### 4.5. Database search

Raw files were processed in PEAKS Online (version 13.0)^[23]^ against the reviewed human UniProtKB proteome (TaxID 9606; release 2025_04).^[24]^ Trypsin specificity with up to two missed cleavages was allowed. Precursor and fragment mass tolerances were 20 ppm and 0.05 Da, respectively. Methylthiolation of cysteine was a fixed modification, and protein N-terminal acetylation and methionine oxidation were variable modifications. Peptide-spectrum matches and protein identifications were filtered at an FDR of 1%.

### 4.6. Peptide statistics and candidate calling

Peptide-level data were processed separately for each cell line using a custom Python script (Python v3.13). Intensities ≤ 0 were treated as missing. Peptides whose sequence occurred in more than one protein accession were removed, and duplicate entries of the same peptide for a protein were collapsed to the entry with the most quantified values (then the highest median intensity). Peptides quantified in at least two replicates of each group were retained, log_2_-transformed and median-centered within each sample. Each peptide was tested with a two-sided Student’s t test with pooled variance, and its log2FC was the difference between the group means (quercetin minus vehicle).

In limited proteolysis, local stabilization reduces peptide release and local destabilization increases it. Candidates were therefore called separately for stabilization (decreasing peptides) and destabilization (increasing peptides). For each protein with at least two eligible peptides, the four peptides with the smallest P values (ties broken by the larger absolute log_2_FC) were combined by Fisher’s method,^[7]^ and the mean log_2_FC of these peptides was taken as the protein effect. Fisher P values were adjusted across proteins within each cell line by the BH procedure.^[25]^ A protein was a candidate for stabilization in a cell line when the adjusted P was ≤ 0.01, the mean log_2_FC of the combined peptides was below −0.5 and the combined peptides decreased consistently (log_2_FC < 0 for at least 2 of 2, 2 of 3 or 3 of 4 peptides). Candidates for destabilization were called with the mirrored rule (mean log_2_FC above +0.5 and the combined peptides increasing). A cell line in which a protein was a candidate is a candidate cell line of that protein. Over the 17 cell lines, 1,180 proteins were candidates for stabilization and 968 for destabilization, 1,802 proteins in total (the two UniProt entries of TMPO, P42166 and P42167, one called in each direction, are counted as one protein; Supplementary Data 1 lists 1,803 accessions).

The number of peptides combined per protein was assessed with a rank-based benchmark (Figure S2a). With five or six combined peptides, at least four or five of them, respectively, had to change in the direction of the call. For each cell line and aggregation setting (the two to six peptides with the smallest P values, or protein-level analysis), candidates were ranked by −log_10_(adjusted P) × |mean log_2_FC|, and the ranks were rescaled linearly to 1–500. Each candidate whose gene symbol was a known quercetin target in DrugBank^[26]^ or a predicted target in SwissTargetPrediction^[27]^ contributed √(10^6^/rescaled rank), and the contributions were summed per cell line (figure of merit adapted from Ref.^[7]^). Top-4 and Top-5 aggregation gave the highest, nearly equal totals. Top-4 aggregation, the setting of the study that introduced Top-N Fisher aggregation,^[7]^ was used for the 17-cell-line screen. The same target lists were used to annotate candidates in Figure S2b,d.

### 4.7. Responsive peptide footprints

Footprints were built separately for the two directions. In each candidate cell line of a protein, peptides with P < 0.05 and log_2_FC < −0.5 (stabilization) or log_2_FC > +0.5 (destabilization) were taken as responsive peptides. A peptide that responded in several candidate cell lines kept its smallest P value. Responsive peptide intervals (UniProt numbering) were merged across cell lines into continuous regions wherever they overlapped; non-overlapping intervals remained separate regions. Each region was assigned the smallest P value among its contributing peptides and was attributed to every candidate cell line that contributed a responsive peptide to it. The footprint of a protein for a set of cell lines (one cell line, a disease-oriented panel or all 17 cell lines) is the union of the regions attributed to at least one of those cell lines; each region keeps its merged extent and P value. The number of footprint peptides of a protein is the number of its responsive peptides.

### 4.8. Structural models and pocket prediction

AlphaFold Protein Structure Database (AlphaFold DB) models (version 6)^[8,9]^ were retrieved by UniProt accession (human proteins for the cell-line data and mouse proteins for the mouse heart data). A model was used only when it was the model of the canonical UniProt entry and every quantified peptide of the protein matched the model sequence at its numbered position; otherwise the protein was recorded as having no structural model. Ligand-binding pockets were predicted on the same models with P2Rank 2.5.1 with default settings,^[10]^ and fpocket 4.2.3^[11]^ was run on every model. The pocket residues of a P2Rank pocket were those listed by P2Rank, and a residue was pocket-lining when any of its heavy atoms lay within 8 Å of any heavy atom of the pocket residues. A pocket qualified when its P2Rank probability was ≥ 0.05 and at least five residues lined it. Pockets with a probability between 0.01 and 0.05 qualified only when an fpocket pocket with a druggability score ≥ 0.5 had its centroid within 8 Å of the P2Rank pocket centroid (centroids computed from the residue centroids of the pocket residues). fpocket was used only for this admission step and did not enter the score. Proteins without a responsive peptide, without an AlphaFold model or without a qualifying pocket were recorded as not scorable. Of the 1,802 candidates of the 17-cell-line screen, 1,313 were structurally scorable (Figure 2d).

### 4.9. Pocket-coverage score

For a protein and a qualifying pocket j, R_j_ denotes the set of pocket-lining residues and F the residues of the footprint that are present in the model. Each pocket-lining residue r takes the support of the footprint residue s that gives the largest weighted proximity, which decays exponentially with the minimum heavy-atom distance d(r,s) and is weighted by the confidence w_s_ of the region covering s:

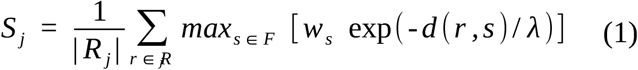

with λ = 6 Å. The confidence weight is

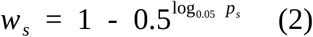

where p_s_ is the P value of the region covering s; w_s_ is 0 at p_s_ = 1, 0.5 at p_s_ = 0.05 and approaches 1 as p_s_ decreases. Where regions overlap, the largest weight is used. Each contribution lies between 0 and 1, so S_j_ ranges from 0 to 1. The distance-weighted pocket-coverage score of the protein is the maximum over its qualifying pockets,

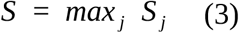

and the pocket that gives S is the pocket shown in the figures. S was computed separately on the stabilization footprint and on the destabilization footprint. A candidate is termed pocket-concordant when its S is at or above the cutoff of its direction (next section). Because pooling cell lines only adds regions, adding a cell line can only maintain or increase S; regions far from a supported pocket neither raise nor lower it. For description, pocket coverage is the percentage of lining residues of the pocket that gives S with at least one heavy atom within 6 Å of a heavy atom of a footprint residue; it does not enter S. Scores were computed with an in-house Python implementation (numpy,^[28]^ scipy).^[29]^

### 4.10. Ligand-free experiments and empirical FDR

Three ligand-free PELSA experiments were performed in THP-1 lysate with three replicates each: two experiments with untreated lysate, processed in parallel with the treated samples, and the vehicle arm of the THP-1 quercetin screen. The nine samples were rearranged into all 840 three-versus-three comparisons (84 ways to leave three samples out, each with 10 splits of the remaining six). Peptides of the ligand-free dataset and the THP-1 screen were matched by UniProt accession and peptide sequence. Each comparison was analyzed with the same candidate calling, footprint construction, pocket definition and scoring as the observed data, separately for stabilization and destabilization, and every protein called in a comparison was counted as a false call. At a cutoff c, the empirical FDR of a direction was

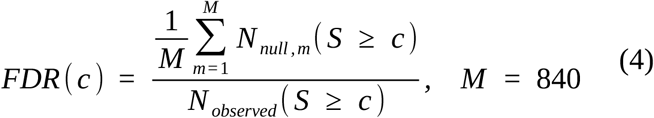

where N_null,m_ is the number of false calls with S ≥ c in comparison m and N_observed_ the number of observed candidates with S ≥ c. The cutoff of each direction is the first S value at which the empirical FDR in THP-1 fell below 1% on the exact curve, evaluated at every observed score without rounding to a grid: S ≥ 0.432 for stabilization and S ≥ 0.537 for destabilization. These two cutoffs were applied to every footprint of the 17-cell-line screen. With the footprint pooled over all 17 cell lines, 101 proteins were pocket-concordant, 86 for stabilization and 15 for destabilization, and none in both directions.

The ligand-free experiments were performed only in THP-1. For footprints other than THP-1 alone, each null footprint was therefore combined with the observed regions of the same protein in the other cell lines of that footprint (for HEK293T, its HEK293T regions), following the pooling rule of the observed analysis; these estimates are THP-1-derived. The empirical FDR shown for the two directions together (Figure 2c) is the sum of the mean null-call counts for the two directions divided by the sum of their observed-call counts. The 840 comparisons share samples and are not independent experiments. The FDR of a single comparison (Figure S6) is its number of false calls divided by the number of observed calls at the same cutoff. For each comparison, experiment mismatch was defined as the number of samples per group that would have to be exchanged for both groups to have the same experiment composition (0–3; Figure S7).

### 4.11. Disease-oriented cell-line panels

Disease-related protein sets were obtained from Kyoto Encyclopedia of Genes and Genomes (KEGG)^[30]^ (accessed 19 October 2026): entry H01358 and pathways hsa04621, hsa04620 and hsa04151 for AD, hsa05210 for CRC and hsa04930 for T2DM. Coverage was the percentage of disease-related proteins identified in a cell line or in a combination of cell lines, relative to those identified in any of the 17 cell lines. Cell lines were added in descending order of their contribution to the proteins not yet covered (ties broken by the larger number of disease-related proteins identified in the cell line, then alphabetically) until at least 95% cumulative coverage was reached (Figure S3). Panel selection used the identified proteomes only and no information from the quercetin response. The panels were: AD, CP-H067, THP-1, A375, HeLa, HUVEC and RKO; CRC, Huh7.5.1, HGC-27, HeLa and RKO; T2DM, A375, HEK293T and CP-H067.

### 4.12. Functional enrichment analysis

GO enrichment of the 101 pocket-concordant proteins was computed with g:Profiler,^[31]^ with all 1,802 candidate proteins as a custom background. Multiple testing was controlled with the g:SCS procedure, and terms with adjusted P < 0.05 were considered significant. Redundant parent terms were removed for display.

### 4.13. Published PELSA datasets

Ten single-concentration comparisons were taken from the three published studies listed below. 2D-PELSA:^[5]^ Spectronaut peptide quantities (PEP.Quantity) from the Source Data of the published article (jPOST JPST004555; ProteomeXchange PXD077155). HeLa lysate with staurosporine (vehicle and 0.2 nM, 2 nM, 20 nM, 200 nM, 2 µM and 20 µM; five replicates each; 35 injections) and BT474 lysate with estradiol (vehicle and 10 nM, 100 nM, 1 µM, 10 µM and 100 µM; five replicates each; 30 injections).

HT-PELSA:^[6]^ precursor matrices from ProteomeXchange PXD062869, with precursor intensities summed per peptide sequence and proteins keyed by the protein group; this rule reproduces Supplementary Dataset 2 of Ref.^[6]^ K562 lysate with staurosporine (vehicle and 0.2 nM, 2 nM, 20 nM, 200 nM, 2 µM, 20 µM and 100 µM; four replicates each; 32 injections), mouse heart lysate with sunitinib (vehicle and seven concentrations from 0.2 nM to 20 µM; four replicates each; 32 injections) and single-dose experiments with dasatinib (5 µM against vehicle, four replicates each) in crude and cleared K562 lysate.

Original PELSA study:^[4]^ Spectronaut peptide quantities from PRIDE PXD034606. HeLa and Jurkat lysates with α-KG (vehicle and 4 µM, 40 µM, 400 µM, 2 mM and 10 mM) or R-2HG (vehicle and 20 µM, 200 µM, 1 mM, 5 mM and 10 mM), four replicates each. Values reported as ’Filtered’ or as zero were treated as missing.

### 4.14. Single-concentration analysis of the published datasets

In each dataset, the samples of one concentration were compared with the vehicle samples: staurosporine and sunitinib, 20 µM; estradiol, 100 µM; dasatinib, 5 µM; α-KG, 2 mM; R-2HG, 5 mM. Comparisons were five versus five replicates for the 2D-PELSA data and four versus four for the other datasets. Peptides were preprocessed and tested as described for the 17-cell-line screen (at least two quantified values per group, median centering, two-sided Student’s t test), implemented in Python. Candidates were called with Top-2 Fisher aggregation: BH-adjusted P ≤ 0.01, both combined peptides changing in the direction of the call and their mean log_2_FC below −0.5 (stabilization) or above +0.5 (destabilization).

Responsive peptides (P < 0.05 and log_2_FC < −0.5, or > +0.5) were mapped onto the AlphaFold model sequence by exact sequence match, overlapping intervals were merged into regions, each region received the smallest P value of its peptides, and S was computed with the same pocket definitions and parameters as above.

Ligand-free mock comparisons were built for each dataset from the samples of its own series that had received vehicle or the lowest concentration. The ten such samples of a five-replicate series give 126 five-versus-five comparisons, and the eight samples of a four-replicate series give 35 four-versus-four comparisons. The group containing the first vehicle replicate served as the control group. The dasatinib experiments have no samples for mock comparisons of their own and no concentration series, and the 35 mock comparisons of the K562 staurosporine experiment, acquired on the same platform, were used for them. Each mock comparison was processed like the observed comparison, and the cutoff of each direction was the first S value at which the empirical FDR (**Equation 4**, with M = 126 or 35) fell below 1%. The Pocket-TID list of a dataset is the set of candidates with S at or above the cutoff of their direction. Cutoffs for stabilization and destabilization were 0.251 and 0.448 (HeLa, staurosporine), 0.296 and 0.354 (K562, staurosporine), 0.418 and 0.472 (BT474, estradiol) and 0.390 and 0.449 (mouse heart, sunitinib); the cutoffs of the other datasets are given in the Source Data.

### 4.15. Published lists, the single-dose rule and validation sets

Published dose–response lists were taken as reported. For 2D-PELSA, they were the proteins with at least one stabilized or destabilized segment in the published analysis. For HT-PELSA staurosporine, they were the protein groups with at least one stabilized or destabilized peptide in Supplementary Dataset 2 of Ref.^[6]^ For sunitinib, they were the proteins with stabilized peptides in the HT-PELSA analysis after the filter of the HT-PELSA analysis code (coefficient of variation of the EC_50_ < 0.25). No dose–response list was published for the dasatinib, α-KG and R-2HG experiments.

Published single-dose lists (Figure 5) were the 1D-PELSA list at 20 µM reported in the 2D-PELSA study and the HT-PELSA single-dose rule at 20 µM (proteins whose lowest-P peptide has −log_10_ P > 4 and log_2_FC < 0). The HT-PELSA rule was applied to the peptide-level test results in the HT-PELSA code repository or, for sunitinib, to our limma comparison of the vehicle and 20 µM samples, because no single-dose table was published.

For the comparison of Figure 6, the 1D-PELSA rule^[4,5]^ was applied to the same comparison as Pocket-TID. Peptides without missing values in the samples compared (for α-KG and R-2HG, in all 24 runs of the series, as in the original analysis) were tested with a limma moderated t test with an intensity-dependent trend^[32]^ on log_2_ quantities. Each protein was represented by its lowest-P peptide and listed for stabilization when P < 0.05 and log_2_FC < −0.3. This implementation reproduced the published peptide statistics of the 2D-PELSA HeLa comparison.

Lists were assessed with the following validation sets. Protein kinases for staurosporine and dasatinib were those in the kinase list of the 2D-PELSA study, which combines KinHub^[33]^ and UniProt kinases. Mouse protein kinases for sunitinib were those listed in the HT-PELSA data. For estradiol, the set was the 16 lysate targets identified by mTSA in the 2D-PELSA study, matched to BT474 proteins by gene name; HGFAC is absent from the BT474 PELSA data. For α-KG and R-2HG, the set was the known α-KG targets listed in **Table S6** of the original PELSA study (114 UniProt accessions; any accession of the protein group). Protein groups were matched across lists through shared UniProt accessions. The published lists include proteins without a scorable structure, which have no S.

Injections are sample injections: the vehicle and treated samples of the single-concentration comparison, and all concentrations including vehicle for a published dose series. The ligand-free injections used to set the FDR are not counted.

### 4.16. Three-versus-three subsets

The 20 µM staurosporine comparisons were repeated with every three-versus-three subset of the replicates: 100 subsets of the five-versus-five HeLa comparison and 16 subsets of the four-versus-four K562 comparison. Each subset list was cut at the first S value at which the empirical FDR fell below 1% over three-versus-three mock comparisons, namely every split of the ligand-free samples of that series into three against three (2,100 splits of ten samples and 280 splits of eight samples). The lists of the two cell lines were merged for each of the 1,600 subset pairs (Figure S12).

### 4.17. Candidates with the same number of footprint peptides

To separate the contribution of S from the number of responsive peptides, the stabilization candidates of each single-concentration comparison that had a score S were grouped by their number of footprint peptides. The groups were set separately for each dataset (two footprint peptides form a group of their own and higher numbers are combined as given in the figure); candidates with a single footprint peptide are not shown. Within each group, the candidates with S at or above the cutoff of the dataset were compared with those below it by the share of validated proteins (protein numbers of all eight datasets in Figure S13). The same comparison was made for the stabilization candidates of the quercetin screen, with dose dependence in the THP-1 concentration series as the validation: for the THP-1 candidates with the THP-1 footprint, and for the candidates of any of the 17 cell lines that were quantified in the series with the pooled footprint (Figure S17). Protein counts are reported without a statistical test.

### 4.18. Candidates under widespread nonspecific responses

For Figure 4, structurally scorable candidates were counted as proteins with the calls for stabilization and for destabilization combined. A protein called in both directions was counted once and was placed at or above the cutoff when at least one of its calls was. For every dataset, S was compared with the cutoffs of the 17-cell-line quercetin screen (0.432 for stabilization and 0.537 for destabilization) and not with the cutoff of the dataset. The 10 mM samples of the α-KG and R-2HG series, a concentration at which the original study reported nonspecific changes across the proteome,^[4]^ were compared with the vehicle samples in the same way as the 2 mM and 5 mM samples (Figure 4a–d). Candidates were grouped by their number of footprint peptides in the direction of the call (Figure 4a,b,e–g); a protein called in both directions with different numbers of footprint peptides was counted in the group of each call. Only the pooled quercetin footprint had proteins called in both directions (39 of the 492 proteins with at least four footprint peptides); no candidate of the other datasets was called in both directions. For the quercetin screen, THP-1 and HEK293T candidates were scored on the footprint of that cell line alone, and candidates of any cell line on the footprint pooled over the 17 cell lines (Figure 4e). In Figure 4g, candidates of the 17-cell-line screen that were quantified in the THP-1 concentration series (680 proteins, 281 of them with at least four footprint peptides) were counted as dose-dependent when their curve ran in the direction of the call. Protein counts are reported without a statistical test.

### 4.19. Strict P-value analysis

For the comparison with a stricter response threshold (Figure S14), each protein was represented by its lowest-P peptide in the limma moderated t test, retained when P < 0.05 and log_2_FC < −0.5 or > +0.5, and proteins were ranked by P. The list was cut at the first P value at which the empirical FDR over the same mock comparisons as for Pocket-TID fell below 1%, separately for stabilization and destabilization. Proteins without a scorable structure were excluded from both lists, so that the two analyses used the same proteins and the same calibration.

### 4.20. Random tryptic peptide control

For each protein in a Pocket-TID list, the S of the observed footprint was compared with that of random footprints in the same protein (Figure S9 and S10). For the published datasets (Figure S9), a Pocket-TID list was built at each concentration in the same way as for the single-concentration analysis (Top-2 Fisher aggregation followed by S) and cut at the first S value at which the empirical FDR (Equation 4) fell below 1% at that concentration, separately for stabilization and destabilization, with the mock comparisons of the dataset (for dasatinib, those of the K562 staurosporine experiment). Destabilization was evaluated at 20 µM for staurosporine, at 5 and 20 µM for sunitinib, at every concentration for estradiol and at 5 µM for dasatinib; concentrations without a list are not shown. The observed footprint was restricted to responsive peptides without a missed cleavage (an internal K or R not followed by P). A random footprint consisted of the same number of theoretical tryptic peptides without a missed cleavage from the AlphaFold model sequence, within the peptide length range of the dataset, carrying the observed peptide weights in random order; overlapping peptides were merged with the largest weight. All placements were enumerated when there were at most 10^6^; otherwise 20,000 random placements were drawn. Proteins for which at least 95% of random placements reached the cutoff of the list were removed, and proteins whose footprint peptides all contained a missed cleavage could not be tested. Observed S and the mean random S per protein were compared with a two-sided Wilcoxon signed-rank test when at least ten proteins were kept.

### 4.21. Independent binding evidence for staurosporine

Proteins of the staurosporine comparisons were assigned one of four levels of evidence that entered none of the analyses (Table S1–S3): level 1, a co-crystal structure with staurosporine (a PDB^[16]^ entry in which a chain of the protein contacts the ligand); level 2, a ChEMBL^[17]^ staurosporine binding record with a pChEMBL value (ChEMBL release 37) without such a structure; level 3, a protein kinase without either; level 4, none of these. For proteins in only one of the Pocket-TID and dose–response lists, the criterion that was not met was evaluated with the published criteria on the published tables (Table S2). KIF23 and THOC2, the candidates below the cutoff shown in Figure 3d,e, are not annotated as kinases (2D-PELSA kinase annotation and KinHub) and have no staurosporine activity record in ChEMBL.

### 4.22. THP-1 quercetin concentration series

THP-1 lysate was incubated with quercetin at 0, 3, 10, 30, 100 and 300 µM, with one sample per concentration, and processed as above. Protein abundance was the summed area of the peptides used for protein quantification in PEAKS (up to three per protein). Curves were fitted with a four-parameter log-logistic model in CurveCurator 0.6.0^[14]^ with the settings used for Kinobeads dose–response data in the CurveCurator study (α = 10%, log_2_ fold-change limit 0.5). Proteins with a significantly decreasing or increasing curve were classified as dose-dependent (48 of 2,525 quantified proteins). The comparison with S used the 214 structurally scorable THP-1 candidates quantified in the series (130 for stabilization and 84 for destabilization), of which 16 were dose-dependent in the direction of their call. S was computed for each with three footprints: THP-1 alone, the AD panel and all 17 cell lines. The dose labels were used only for this comparison and did not contribute to candidate calling, footprint construction, panel selection or cutoff calibration. For Figure S16, the log_2_ ratio to 0 µM of every quantified protein was centered on its median at each concentration, and the spread was described by the robust standard deviation (1.4826 × median absolute deviation) and by the number of proteins beyond ±1 log_2_ unit.

### 4.23. Comparison with published thermal proteome profiling data

The stabilization candidates of the 17-cell-line screen were compared with the 37 proteins reported as stabilized by 100 µM quercetin in intact HEK293T cells in a cellular thermal shift assay with mass spectrometric readout.^[15]^ The comparison was restricted to the proteins that were in the protein table of that study and had at least two eligible peptides in at least one of the 17 cell lines (3,098 proteins, including 36 of the 37). Among them, 484 were structurally scorable candidates for stabilization in at least one cell line; with the footprint of all 17 cell lines, 65 had S at or above the stabilization cutoff and 419 were below it. The numbers of reported stabilized proteins in the two groups were compared with a two-sided Fisher’s exact test (Table S4). The published list was used only for this comparison.

### 4.24. Ligand placement on AlphaFold models

For display, crystal ligands were placed on AlphaFold models by local superposition: Cα atoms of crystal residues within 12 Å of the ligand were paired with model residues through a global sequence alignment (gemmi)^[34]^ and superposed,^[35]^ and the fit was repeated after removing pairs that deviated by more than 3 Å. Staurosporine from the co-crystal structures of CDK2 (PDB 1AQ1)^[12]^ and PAK4 (PDB 5VED)^[13]^ was placed in this way on the models in Figure 3a,b, and quercitrin from the RSK2 complex (PDB 8EQ5)^[36]^ on the RPS6KA3 model in Figure 7d. The staurosporine placements had a root-mean-square deviation (RMSD) of 0.77 Å over 66 Cα atoms (CDK2) and 0.57 Å over 68 Cα atoms (PAK4). Model residues with any heavy atom within 4.5 Å of a placed ligand heavy atom were taken as ligand-contacting residues. All 20 (CDK2) and all 21 (PAK4) ligand-contacting residues line the pocket that gives S, which is the only qualifying pocket of CDK2. The crystal structures were used only for display and evaluation and not for pocket definition or scoring.

### 4.25. Molecular docking

The three-dimensional structure of quercetin was obtained from PubChem,^[37]^ minimized with the MM2 force field in Chem3D and converted to PDBQT format in AutoDockTools 1.5.7.^[38]^ Receptor coordinates were taken from the Protein Data Bank^[16]^ (IRAK4, PDB 8TVN);^[39]^ water molecules and co-crystallized ligands were removed in PyMOL before receptor preparation in AutoDockTools. Global docking was performed with AutoDock Vina^[40]^ with a grid encompassing the complete receptor, and the lowest-energy pose was retained for inspection in PyMOL and LigPlot+.^[41]^

### 4.26. SPR

Binding to recombinant human IRAK4 (MedChemExpress, cat. no. HY-P73255) was measured on a Biacore 8K with a CM5 sensor chip. IRAK4 was immobilized by amine coupling after surface activation with 1-ethyl-3-(3-dimethylaminopropyl)carbodiimide and N-hydroxysuccinimide; remaining reactive groups were blocked with ethanolamine, and a reference flow cell was prepared in parallel without protein. Coupling was performed in 1× PBS-P+ (pH 7.4), and the running buffer was 1× PBS-P+ (pH 7.4) containing 5% (v/v) DMSO. Quercetin was injected at 3.125, 6.25, 12.5, 25, 50 and 100 µM and, as a positive control, the IRAK4 inhibitor zimlovisertib (PF-06650833) at 3.125, 6.25, 12.5, 25, 50 and 100 nM, each at 30 µL min^−1^ for 60 s. The surface was regenerated with 10 mM glycine-HCl (pH 2.0) for 5 min. The exported sensorgrams contained approximately 60 s of association and 90 s of dissociation. After solvent correction and reference subtraction, the mean responses at 55–60 s were fitted by nonlinear least squares to a 1:1 Langmuir concentration–response isotherm, R(C) = R_max_ C/(K_D_ + C). These fits gave apparent K_D_ values of 20.3 µM for quercetin and 33.4 nM for zimlovisertib (Figure 8d). One concentration series was measured for each compound.

### 4.27. Structure visualization

Structures were rendered with PyMOL (open-source, version 3.1.0). In AlphaFold models, residues with pLDDT scores < 55 outside the footprint were hidden, and for some proteins only part of the model is shown (residue ranges in the figure legends). The pocket that gives S is drawn as a translucent sphere centered on the centroid of the heavy atoms of its P2Rank pocket residues.

### 4.28. Statistics and reproducibility

Quercetin PELSA was performed with three replicates per condition in each cell line (n = 3 versus 3). Replicate reproducibility (Figure S1) was assessed in each cell line from protein areas: proteins with a non-zero area in at least two of the three replicates of each group were retained, Spearman correlations were computed for each pair of samples over the proteins with non-zero areas in both samples, and the correlations were averaged over the three pairs within each group and over the nine vehicle–quercetin pairs. The ligand-free calibration used three ligand-free THP-1 experiments with three replicates each (840 three-versus-three comparisons sharing samples). The published datasets had five (2D-PELSA) or four (HT-PELSA and the original PELSA study) replicates per condition. The THP-1 concentration series had one sample per concentration. Peptide-level tests were two-sided Student’s t tests with pooled variance, protein-level evidence was combined by Fisher’s method and adjusted by the BH procedure, and enrichment was corrected with g:SCS. Kinases found by only one of two lists were compared with a two-sided exact sign test (Figure 5g). For the three-versus-three subsets, the kinase shares of two lists were compared using a paired comparison, the kinase counts with an exact McNemar test, and confidence intervals of shares are Wilson intervals; subsets share replicates, so no combined P value is given (Figure S12). Observed and random footprints were compared with two-sided Wilcoxon signed-rank tests. Analyses were performed using Python, with P2Rank 2.5.1, fpocket 4.2.3, CurveCurator 0.6.0 and PyMOL 3.1.0. No statistical method was used to predetermine sample size, no data were excluded from the analyses, the experiments were not randomized and the investigators were not blinded to allocation during experiments and outcome assessment.

## Acknowledgements

This work was supported by the National Natural Science Foundation of China (Nos. 32171432 and 31971352), the National Key Research and Development Program of China (No. 2022YFC3400202), and the Science and Technology Commission of Shanghai Municipality (No. 25SF1907002).

## Conflict of Interest

The authors declare no financial or commercial conflicts of interest.

## Data Availability Statement

The mass spectrometry proteomics data from the 17-cell-line screen, the ligand-free THP-1 experiments and the THP-1 concentration series have been deposited to the ProteomeXchange Consortium via the PRIDE^[42]^ partner repository with the data set identifier PXD078739. The publicly available data sets reanalyzed here are available from jPOST (JPST004555; ProteomeXchange PXD077155; 2D-PELSA), ProteomeXchange PXD062869 (HT-PELSA) and PRIDE PXD034606 (original PELSA study). Structural models were obtained from the AlphaFold DB, crystal structures from the PDB (1AQ1, 5VED, 8EQ5 and 8TVN) and bioactivity records from ChEMBL release 37. Pocket-coverage scores, footprints and pocket assignments for all candidates are provided in Supplementary Data 1, and the per-protein evidence for the staurosporine data sets and the per-protein lists of the ten single-concentration comparisons in Supplementary Data 2. Source data are provided with this paper.

## Code Availability

The Python code for peptide statistics and candidate calling, footprint construction, the pocket-coverage score, the empirical FDR, the counts of candidates by number of footprint peptides and the limma-based single-dose and strict P-value analyses has been deposited on Zenodo (reserved DOI: 10.5281/zenodo.24684630). The code will be made publicly available upon publication.

## Supporting Informationg

Supporting Information accompanies this manuscript.

## Funding

National Natural Science Foundation of China (Nos. 32171432 and 31971352); National Key Research and Development Program of China (No. 2022YFC3400202); Science and Technology Commission of Shanghai Municipality (No. 25SF1907002).

## Notes

### Competing Interest Statement

The authors have declared no competing interest.

