## Supplementary Information for "Peptide–pocket concordance identifies protein targets from widespread proteomic responses to small molecules"


#### Contents


Figure S1. Replicate agreement within and between treatment groups across 17 cell lines.

Figure S2. Peptide aggregation and the distribution of quercetin candidates across cell lines.

Figure S3. Cell-line panels selected by coverage of disease-associated proteins.

Figure S4. Calibration of pocket coverage for quercetin-induced stabilization.

Figure S5. Calibration of pocket coverage for quercetin-induced destabilization.

Figure S6. Variation in background stabilization calls across 840 ligand-free comparisons.

Figure S7. Background calls vary with the experiment composition of ligand-free groups.

Figure S8. Quercetin footprints with high and low pocket coverage.

Figure S9. Observed and randomized peptide footprints in six published PELSA data sets.

Figure S10. Observed and randomized quercetin footprints in 17 cell lines.

Figure S11. Independent evidence for Pocket-TID candidates outside the published dose-series lists.

Figure S12. Kinase recovery with three treated and three vehicle replicates per cell line.

Figure S13. Validated stabilization candidates within peptide-count groups.

Figure S14. Pocket-TID and peptide P-value filtering at the same empirical FDR threshold.

Figure S15. Quercetin dose–response profiles in THP-1 lysate.

Figure S16. Proteome-wide variation across the THP-1 quercetin concentration series.

Figure S17. Independent dose support for quercetin stabilization candidates grouped by footprint size.

Table S1. Independent binding evidence for the regions of Figure 5a,d

Table S2. Criteria not met by the proteins in only one of the two lists

Table S3. Proteins in the Pocket-TID list or the dose–response list only, staurosporine data sets

Table S4. Stabilization candidates among the proteins reported as stabilized by quercetin in intact cells


#### Supporting Figure

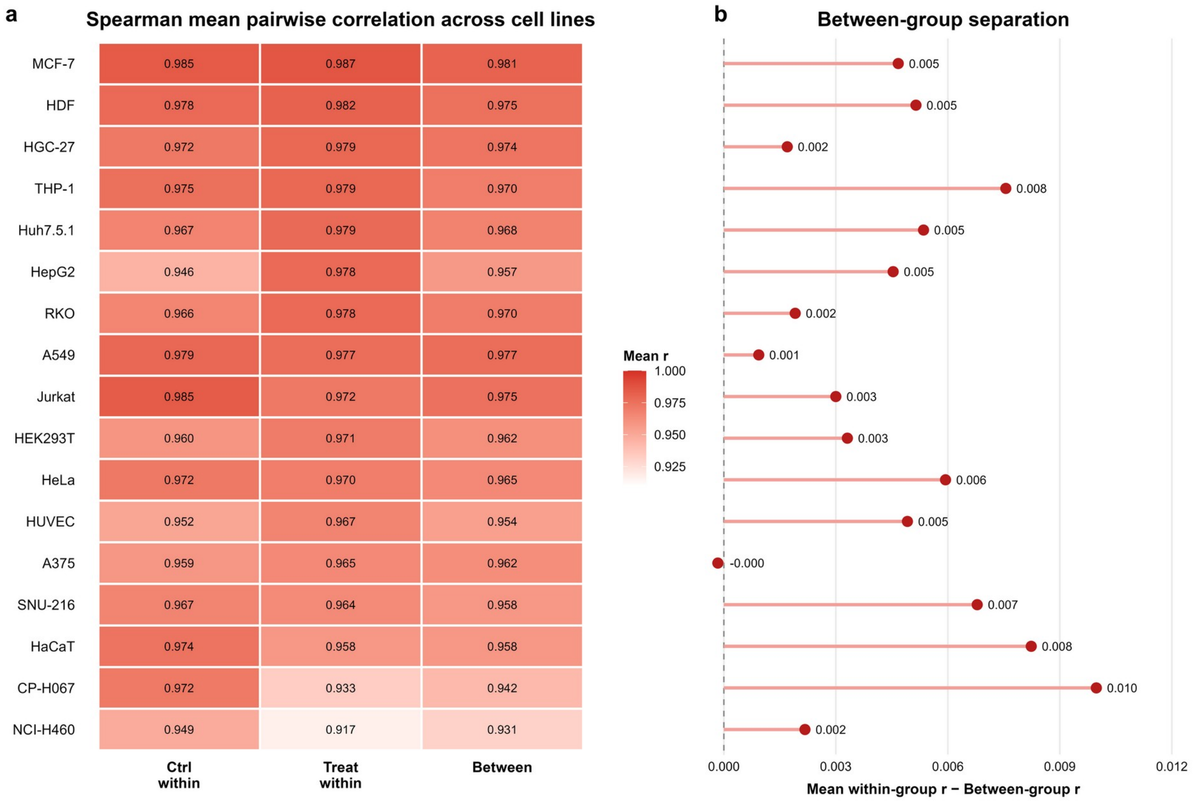



**Figure S1.** Replicate agreement within and between treatment groups across 17 cell lines. a, Mean pairwise Spearman correlations of protein peak areas within vehicle-treated replicates, within quercetin-treated replicates (20 µM) and between conditions. Each cell line had three replicates per group. The means summarize three sample pairs within each group and nine pairs between groups. b, Difference between the mean within-group and between-group correlations for each cell line. Positive values indicate greater agreement within treatment groups.

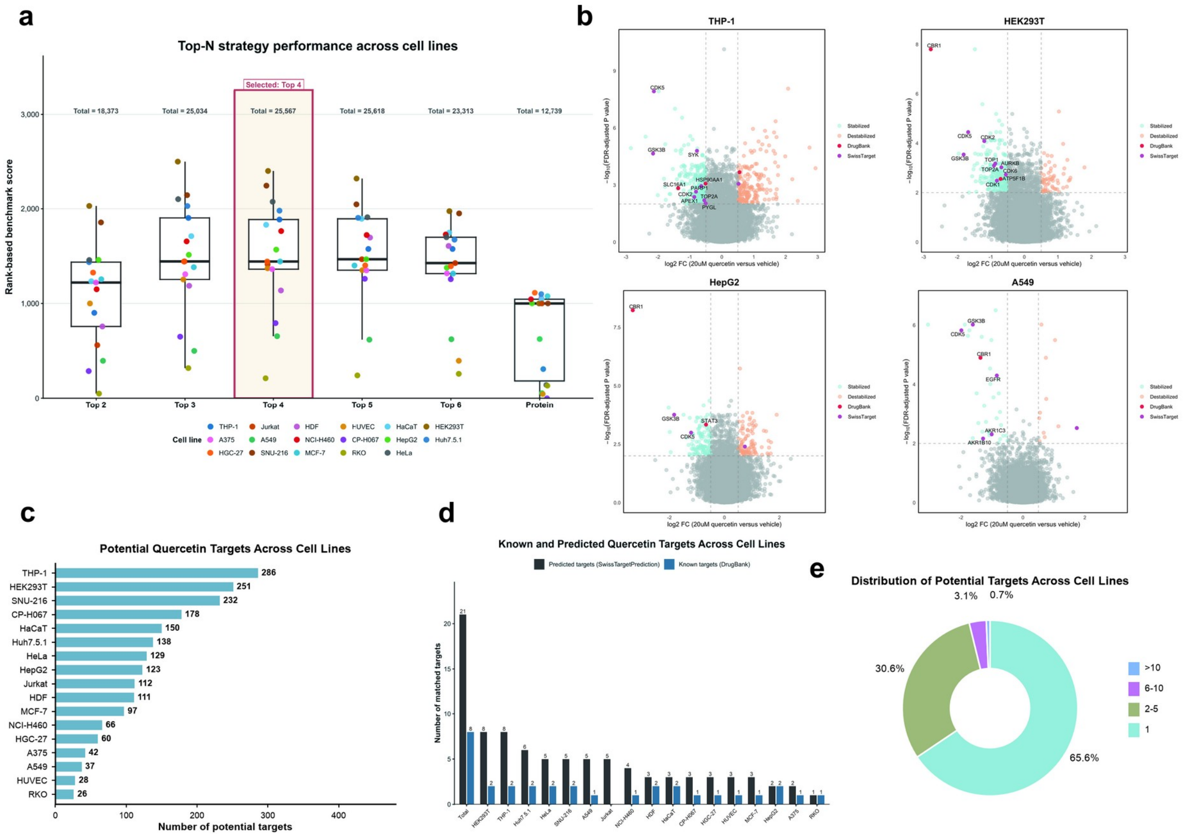


**Figure S2.** Peptide aggregation and the distribution of quercetin candidates across cell lines. a, Rank-based recovery of DrugBank-reported and SwissTargetPrediction-predicted quercetin targets using Top-2 to Top-6 Fisher aggregation or protein-level analysis. Each point represents one cell line ($n = 17$). Boxes show medians and interquartile ranges (IQR). Whiskers extend to the most extreme points within $1.5 \times$ IQR of each box. Totals above the boxes sum the benchmark scores across lines. Top-4 (outlined) was used in the screen, following the published aggregation method (ref. 7). b, Top-4 volcano plots for THP-1, HEK293T, HepG2 and A549. Dashed lines mark $\log_2$ fold changes of $\pm 0.5$ and a Benjamini–Hochberg-adjusted Fisher $P$ of 0.01. Colors indicate response direction and reported or predicted target status. c, d, Stabilization candidates per line (c) and candidates matching each target source (d). The total in d counts distinct proteins across the screen. e, Distribution of the 1,180 distinct stabilization candidates by the number of cell lines in which they were candidates.

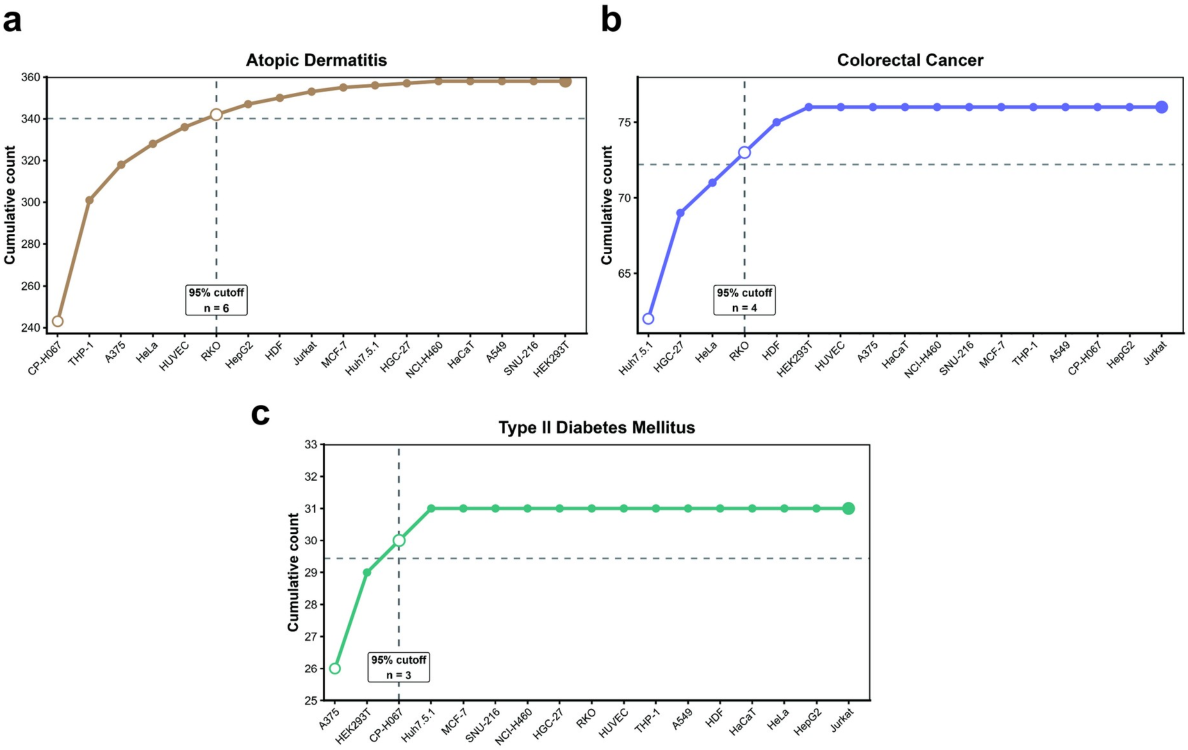


**Figure S3.** Cell-line panels selected by coverage of disease-associated proteins. a–c, Cumulative numbers of proteins associated with atopic dermatitis (a), colorectal cancer (b) and type 2 diabetes (c). Each step adds the cell line contributing the most previously uncovered proteins from the corresponding KEGG set. Selection used the identified proteomes independently of the quercetin measurements. Horizontal dashed lines mark 95% of the disease-associated proteins detected across all 17 lines (358, 76 and 31 proteins, respectively). Vertical dashed lines mark the resulting panels of six, four and three lines. Open circles denote the first and last lines selected. The large filled circle shows coverage with all 17 lines.

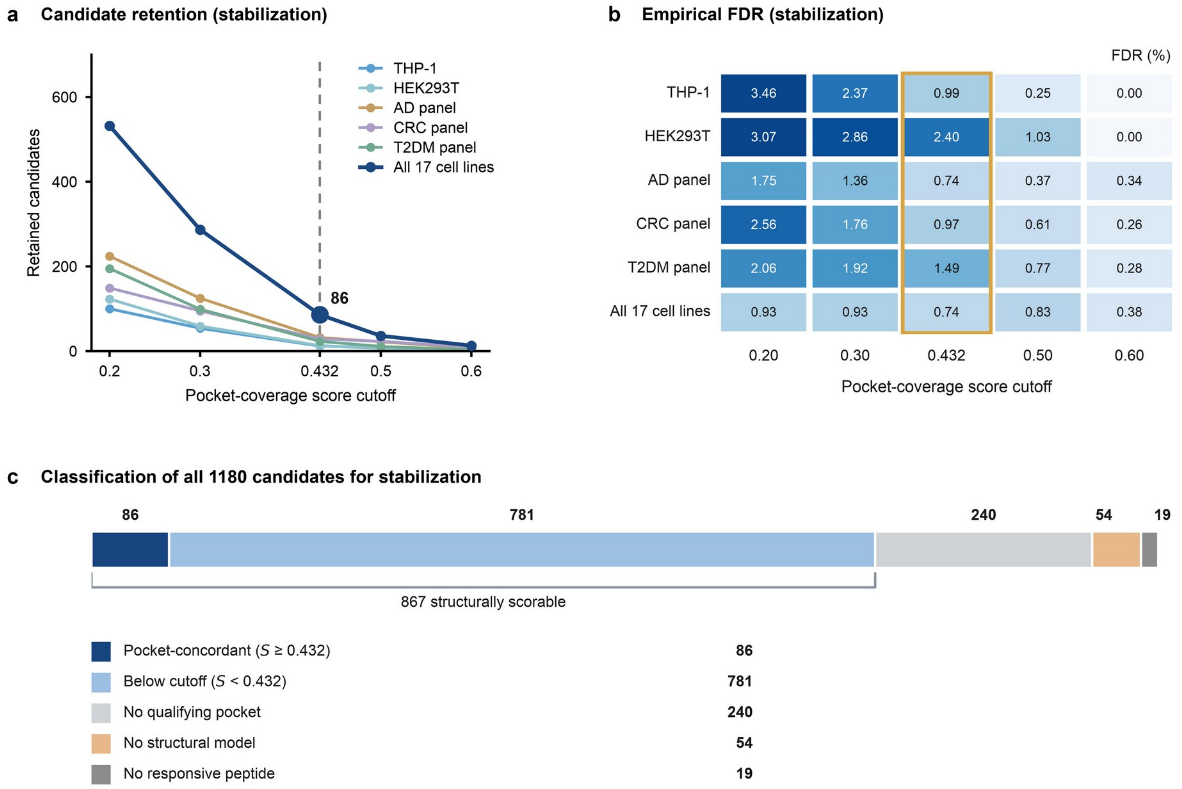



**Figure S4.** Calibration of pocket coverage for quercetin-induced stabilization. a, Stabilization candidates retained as the score cutoff increases. Curves show footprints from THP-1, HEK293T, the three disease-oriented panels and all 17 lines. The dashed line marks the THP-1-derived cutoff of 0.432. The large point marks the 86 proteins retained with the pooled 17-line footprint. b, Empirical FDR for each footprint source and cutoff, calculated from 840 ligand-free comparisons as in Figure 2a. The outline marks $S \geq 0.432$. c, Structural classification of the 1,180 statistical stabilization candidates. Of these, 867 were scorable using the pooled footprint.

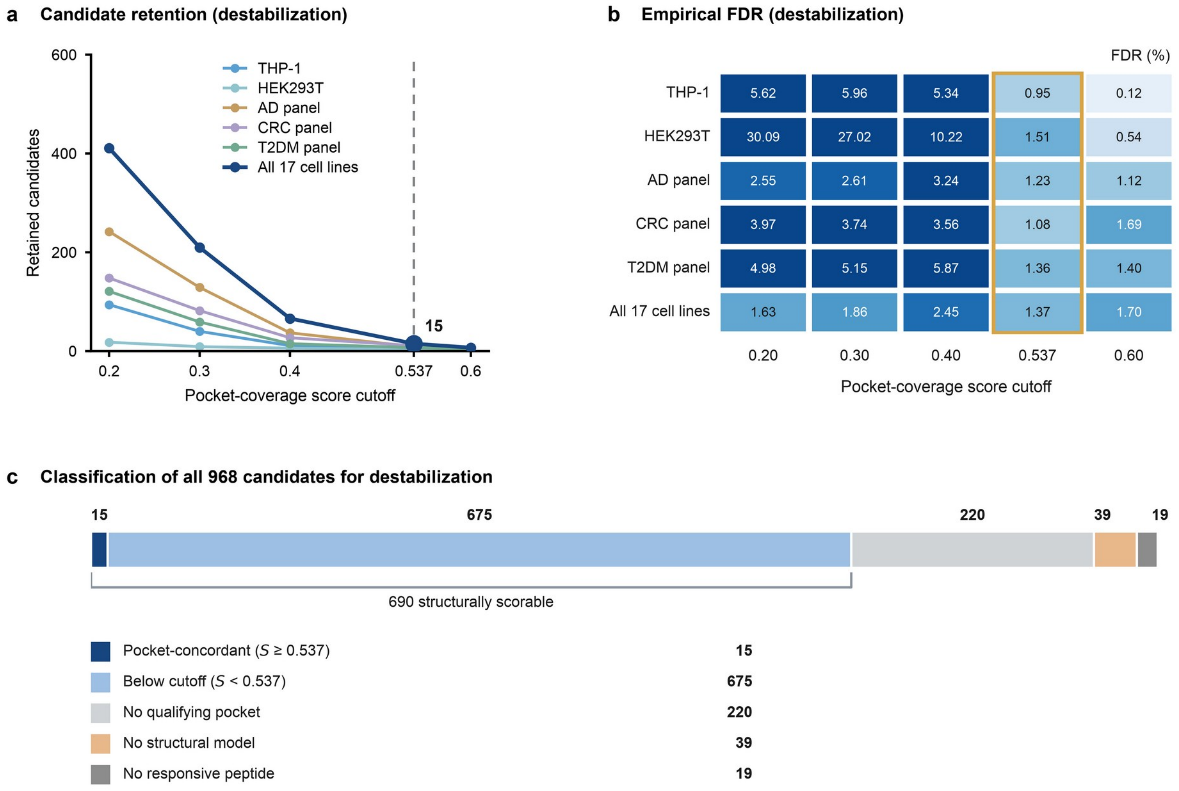



**Figure S5.** Calibration of pocket coverage for quercetin-induced destabilization. a, Destabilization candidates retained as the score cutoff increases for the two individual lines, three disease-oriented panels and all 17 lines. The dashed line marks the THP-1-derived cutoff of 0.537. The large point marks the 15 proteins retained with the pooled 17-line footprint. b, Empirical FDR for the same footprint sources and cutoffs, calculated as in Figure 2a. The outline marks $S \geq 0.537$. c, Structural classification of the 968 statistical destabilization candidates. Of these, 690 were scorable using the pooled footprint.

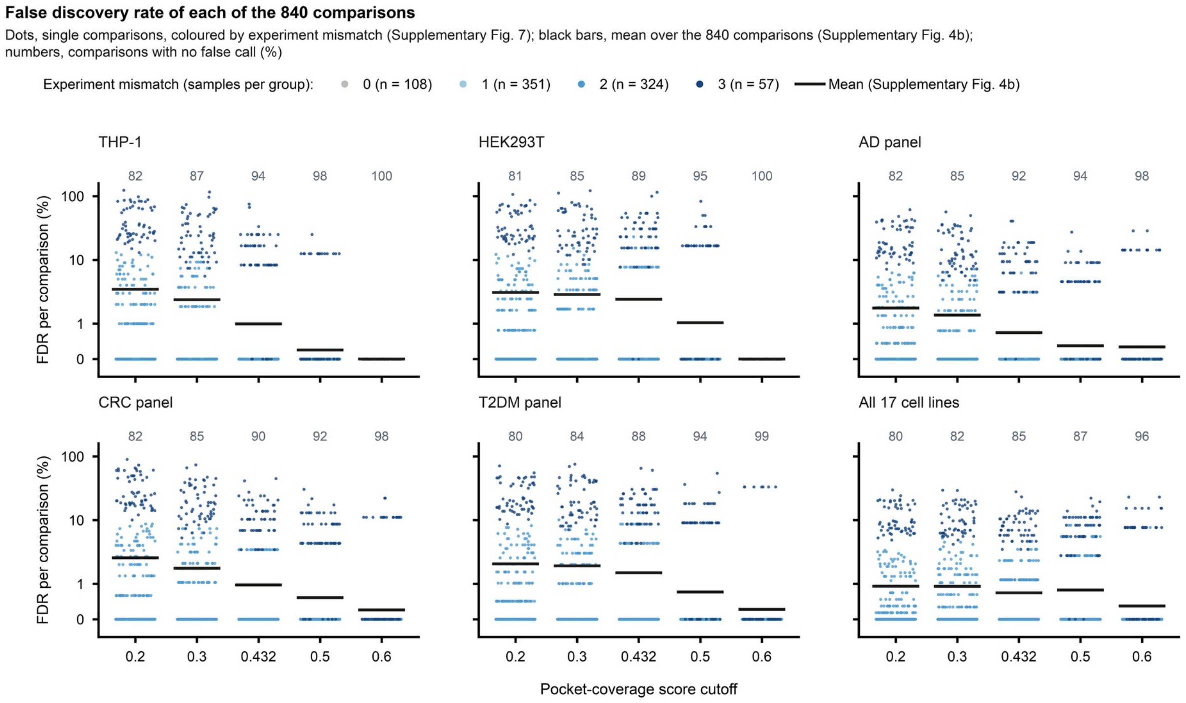


**Figure S6.** Variation in background stabilization calls across 840 ligand-free comparisons. Each dot represents one three-versus-three comparison drawn from nine ligand-free THP-1 samples. At each cutoff, the number of background calls is expressed as a percentage of observed stabilization calls meeting that cutoff. The six plots correspond to the footprint sources in Figure S4. Colors indicate differences in experiment composition between groups (Figure S7). Black bars mark the mean over all comparisons, as reported in Figure S4b. Percentages above the points give the fraction of comparisons with zero background calls. The vertical scale is linear from 0 to 1% and logarithmic above 1%.

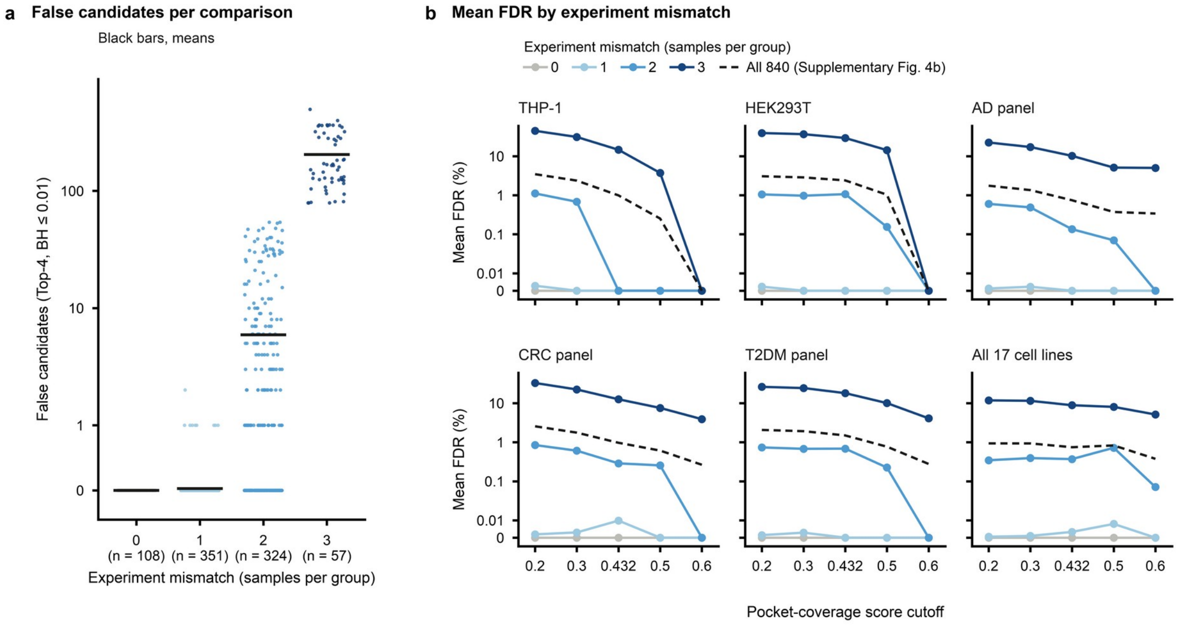


**Figure S7.** Background calls vary with the experiment composition of ligand-free groups. a, Statistical stabilization candidates per ligand-free comparison (Top-4 Fisher aggregation, Benjamini–Hochberg-adjusted $P \leq 0.01$). Mismatch is the number of samples per group that would need to be exchanged to match the groups’ experiment composition. Mismatch classes 0–3 contain 108, 351, 324 and 57 comparisons, respectively. Black bars mark means. b, Mean empirical FDR by mismatch class at each score cutoff and for each footprint source. Dashed lines mark the mean across all 840 comparisons. Each vertical scale is linear from zero to the first positive tick and logarithmic above it.

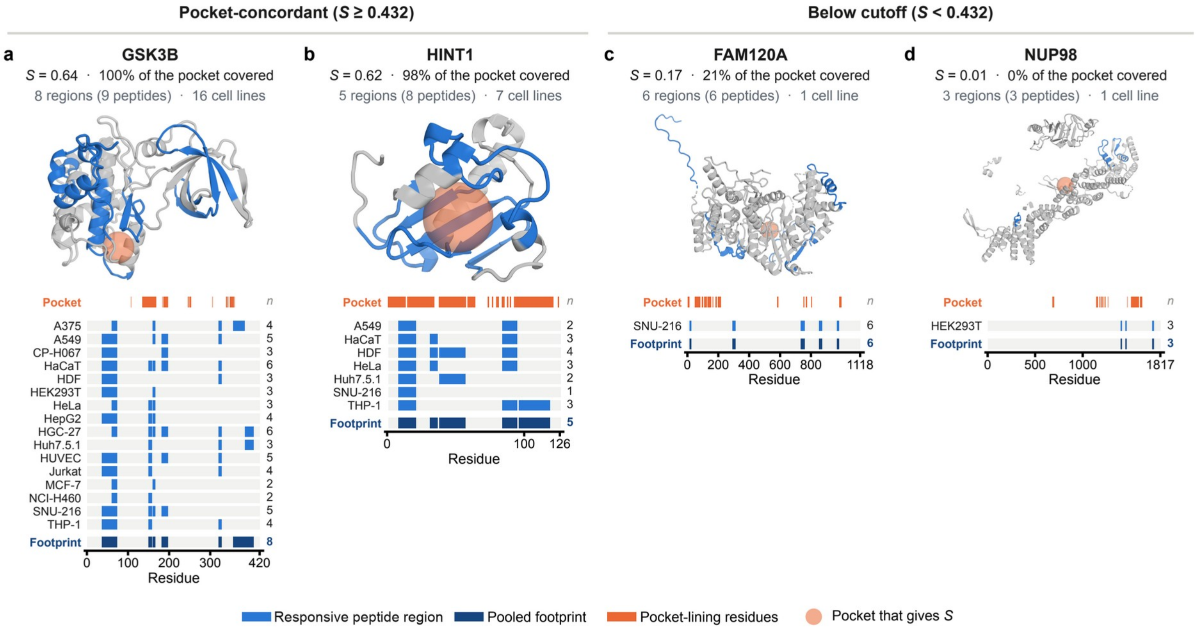



**Figure S8.** Quercetin footprints with high and low pocket coverage. a–d, Responsive regions of GSK3B (a), HINT1 (b), FAM120A (c) and NUP98 (d) mapped onto AlphaFold models. Blue marks the footprint pooled across contributing cell lines. Orange spheres mark the highest-scoring pockets. The sequence tracks show pocket-lining residues, individual cell-line responses and the pooled regions. Numbers at right give region counts. GSK3B and HINT1 passed the stabilization cutoff ($S \geq 0.432$). FAM120A and NUP98 scored below it. The coverage percentage gives the fraction of pocket-lining residues within 6 Å of a footprint residue. For HINT1, five responsive regions covered 98% of these residues ($S = 0.62$). For FAM120A, six regions covered 21% ($S = 0.17$).

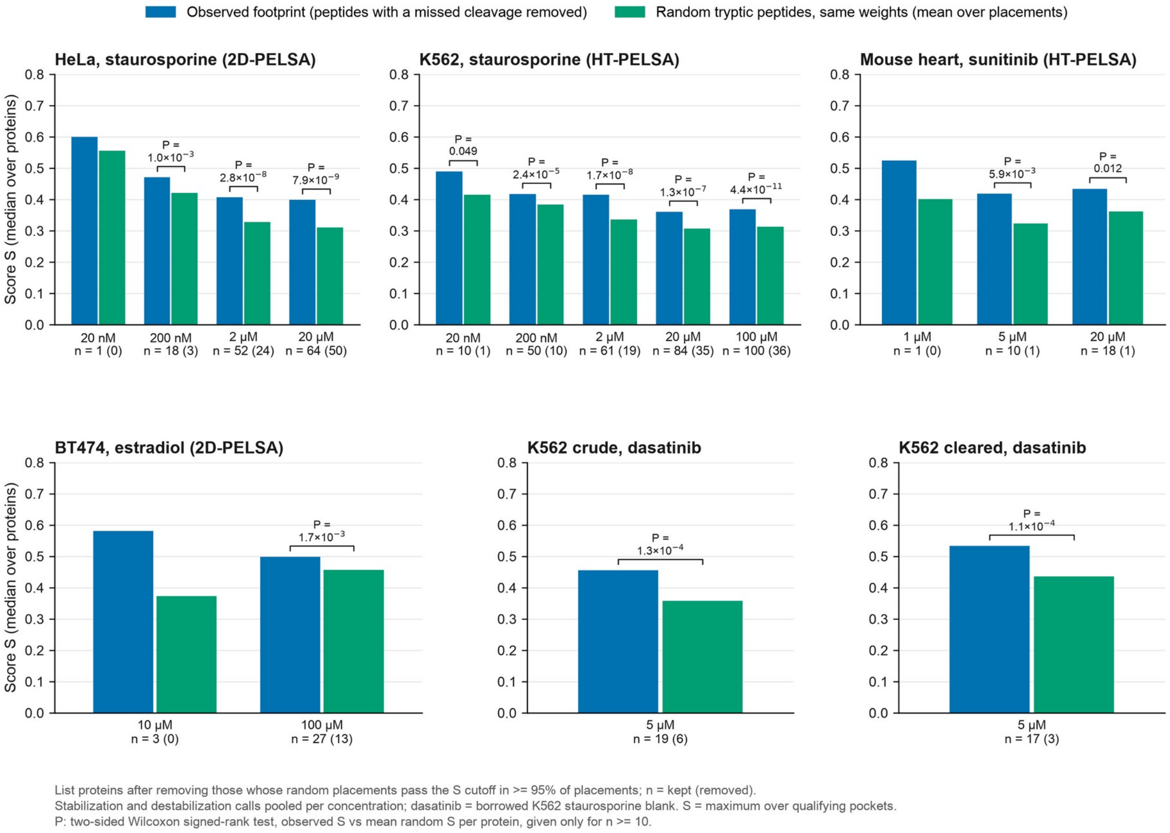



**Figure S9.** Observed and randomized peptide footprints in six published PELSA data sets. Pocket-coverage scores for proteins selected by Pocket-TID at each indicated concentration. Observed footprints were restricted to peptides without a missed cleavage. Each randomized footprint contained the same number of theoretical tryptic peptides without a missed cleavage from the same protein, with observed peptide weights assigned in random order. $S$ was recalculated over qualifying pockets at each placement. Proteins were excluded if at least 95% of random placements reached the cutoff for the list. Blue bars show the median observed $S$ across retained proteins. Green bars show the median of their per-protein mean random scores. Labels give the number retained and, in parentheses, the number removed. Calls in both response directions were pooled per concentration. Only concentrations yielding a list are shown. $P$ values are from two-sided Wilcoxon signed-rank tests of paired protein scores for groups with at least ten retained proteins.

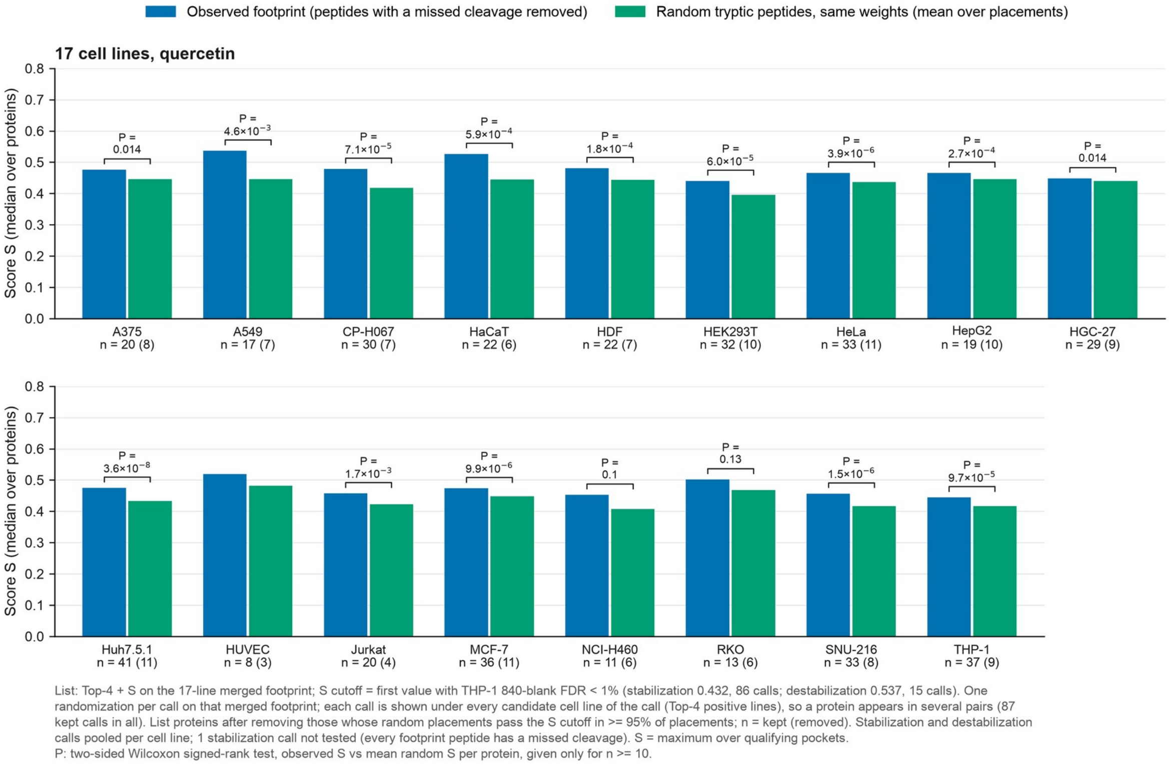


**Figure S10.** Observed and randomized quercetin footprints in 17 cell lines. The 86 stabilization calls and 15 destabilization calls from the quercetin screen were assessed using the randomization in Figure S9. Each pooled footprint was randomized once and appears under every line in which the protein met the candidate criteria for that response direction. After exclusions, 87 calls contributed to the figure. Groups from different cell lines therefore share proteins. Blue bars show the median observed $S$ and green bars the median per-protein mean random $S$. Labels give retained counts and removed counts in parentheses. Two-sided Wilcoxon signed-rank tests compare paired protein scores for groups with at least ten retained calls.

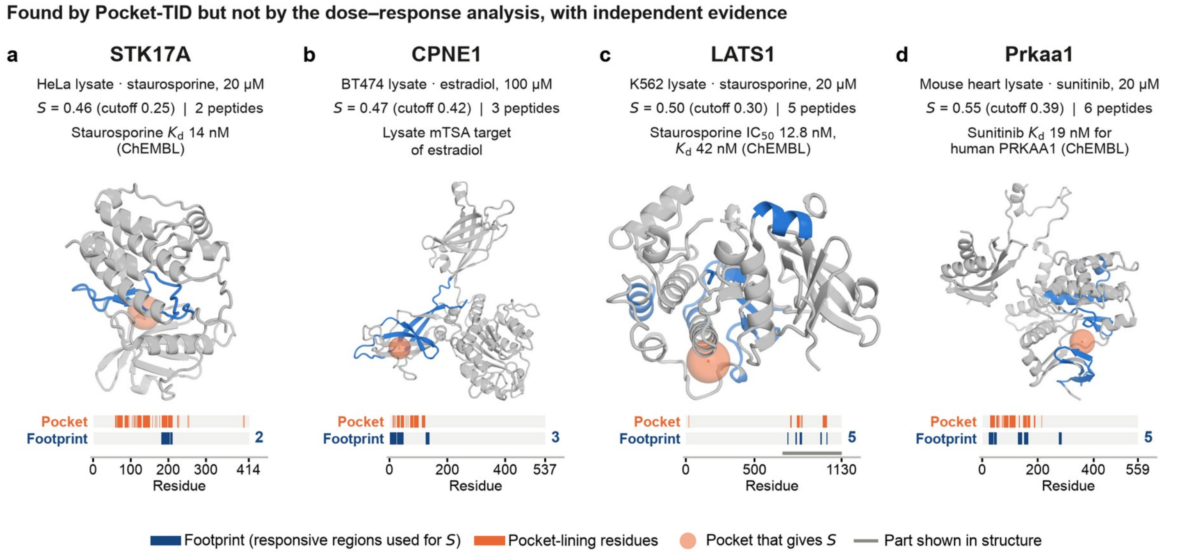


**Figure S11.** Independent evidence for Pocket-TID candidates outside the published dose-series lists. a–d, Stabilization footprints of STK17A in HeLa lysate treated with staurosporine (a), CPNE1 in BT474 lysate treated with estradiol (b), LATS1 in K562 lysate treated with staurosporine (c) and Prkaa1 in mouse heart lysate treated with sunitinib (d). Each protein passed the Pocket-TID cutoff in its data set. CPNE1 was independently identified by lysate matrix thermal shift assay. ChEMBL records give staurosporine $K_D$ values of 14 nM for STK17A and 42 nM for LATS1, and a sunitinib $K_D$ of 19 nM for human PRKAA1. Blue marks responsive regions on the AlphaFold models, and orange marks the selected pockets and their lining residues. Sequence tracks give the footprint and region count. Gray bars mark the displayed sequence interval (LATS1, residues 700–1130). Residues with pLDDT < 55 were omitted unless part of the footprint.

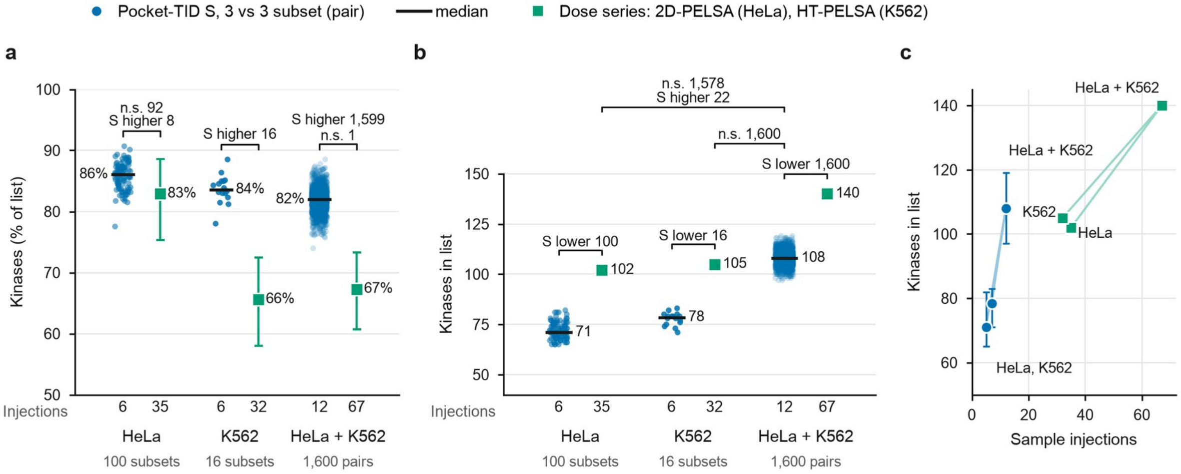


**Figure S12.** Kinase recovery with three treated and three vehicle replicates per cell line. a, b, Kinase fraction (a) and kinase count (b) in every three-versus-three subset of the 20 µM staurosporine comparisons. HeLa yielded 100 subsets, K562 yielded 16 and combining the two lines yielded 1,600 subset pairs. Blue points denote subsets or pairs and black lines mark medians. Green squares show the full dose-series results. Intervals in a are 95% Wilson confidence intervals. Bracket labels count comparisons in which the Pocket-TID result was higher, lower or not significant at $P < 0.05$. Kinase fractions were compared using a paired test and kinase counts using an exact McNemar test. The subsets share replicates. c, Kinases recovered against screening injections. Points and bars for the three-versus-three screens show the median and range. Pooling HeLa and K562 recovered a median of 108 kinases in 12 screening injections. Injection counts include vehicle and exclude calibration injections.

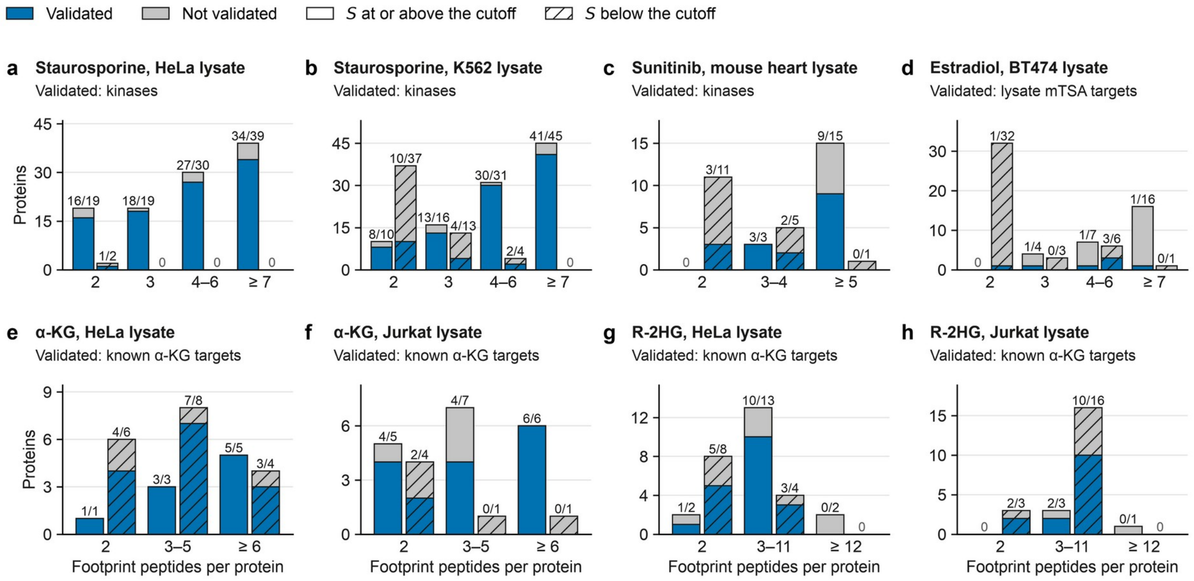


**Figure S13.** Validated stabilization candidates within peptide-count groups. a–d, Counts of scorable stabilization candidates grouped by the number of footprint peptides. The validation sets are kinases for staurosporine in HeLa (a) and K562 (b), mouse kinases for sunitinib in heart lysate (c) and estradiol targets from a lysate matrix thermal shift assay in BT474 (d). e–h, Corresponding counts for 2 mM α-ketoglutarate (α-KG) in HeLa (e) and Jurkat (f) and 5 mM R-2-hydroxyglutarate in HeLa (g) and Jurkat (h). All four panels use the published set of known α-KG targets. Solid and hatched bars distinguish candidates at or above and below the score cutoff of the data set. Blue segments mark validated proteins and gray segments the remaining candidates. Labels give validated proteins per group. For example, among K562 proteins with exactly two footprint peptides, 8 of 10 above the cutoff and 10 of 37 below it were kinases. Single-peptide footprints are omitted.

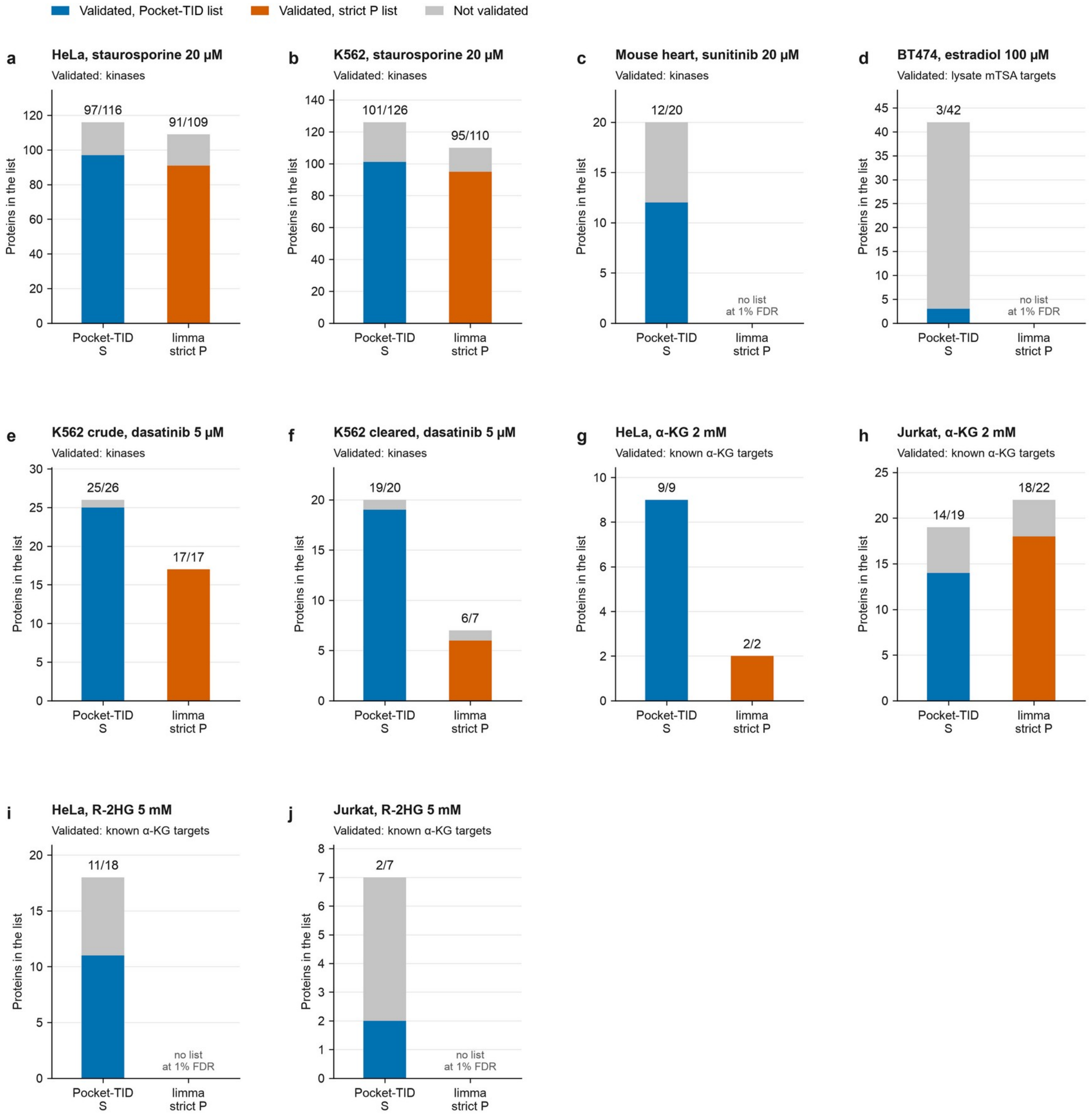


**Figure S14.** Pocket-TID and peptide P-value filtering at the same empirical FDR threshold. a–d, Validated proteins and total candidates recovered from the same single-concentration comparisons for 20 µM staurosporine in HeLa (a) and K562 (b), 20 µM sunitinib in mouse heart (c) and 100 µM estradiol in BT474 (d). e–j, Corresponding comparisons for 5 µM dasatinib in crude (e) and cleared (f) K562 lysates, 2 mM α-KG in HeLa (g) and Jurkat (h), and 5 mM R-2HG in HeLa (i) and Jurkat (j). The validation sets are kinases for the kinase inhibitors, lysate mTSA targets for estradiol and published α-KG targets for both metabolites. Both analyses used structurally scorable proteins and the same background comparisons. Pocket-TID ranked candidates by $S$ after Top-2 aggregation. The *P*-value analysis ranked proteins by their lowest-*P* responsive peptide (limma moderated t test, $P < 0.05$ and absolute $\log_2$ fold change > 0.5). Cutoffs were set separately for each direction at empirical FDR < 1%, then calls were combined. Blue and orange segments show validated proteins recovered by Pocket-TID and *P*-value filtering, respectively. Gray segments show other candidates. Labels give validated proteins per list. “No list at 1% FDR” indicates that neither direction reached the criterion.

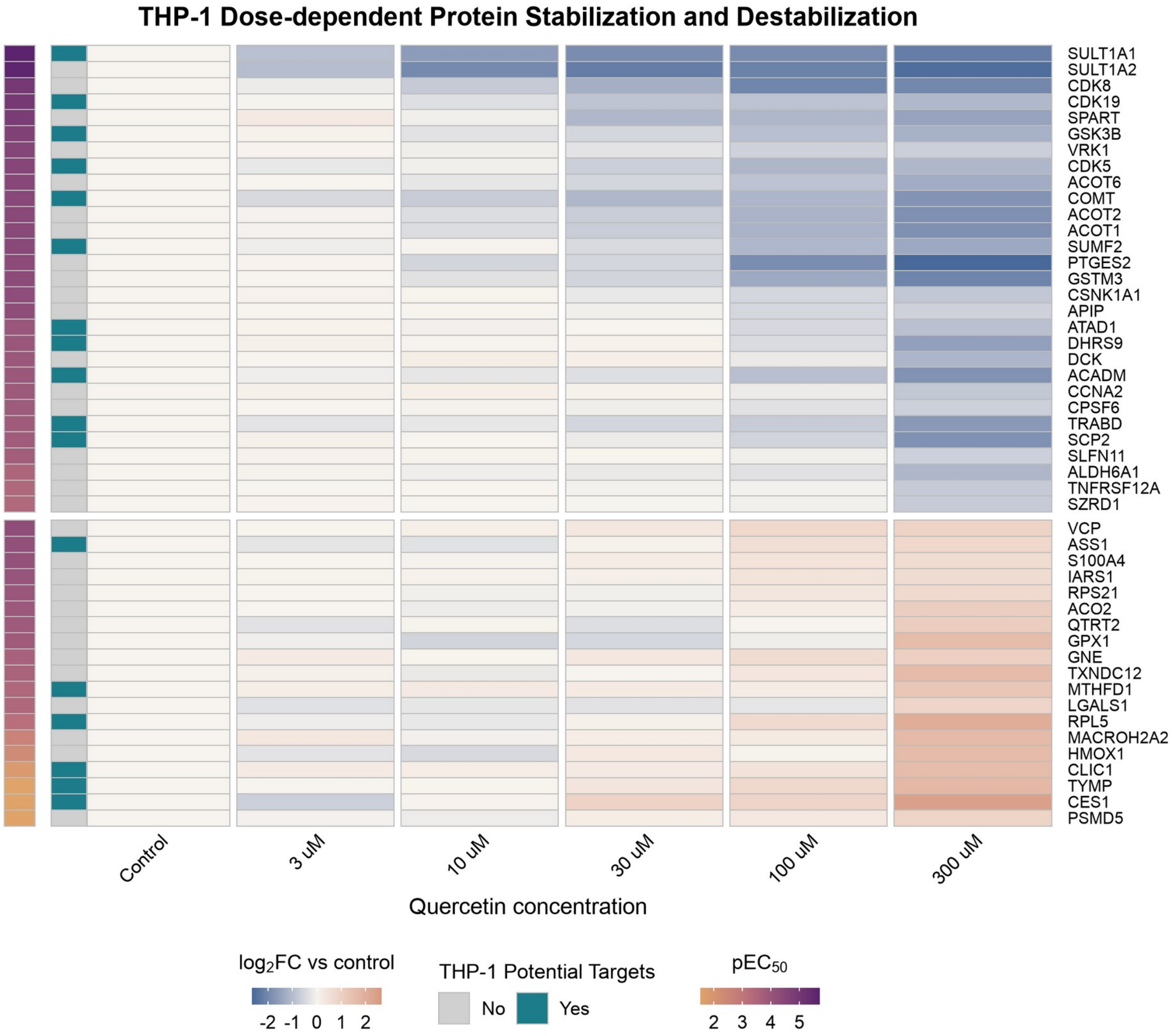



**Figure S15.** Quercetin dose–response profiles in THP-1 lysate. Heatmap of the 48 dose-dependent proteins identified by CurveCurator among 2,525 quantified in THP-1. Colors show $log_2$ fold change relative to vehicle at 3, 10, 30, 100 and 300 µM quercetin. The upper block contains 29 decreasing curves (stabilization) and the lower block 19 increasing curves (destabilization). Rows are ordered by fitted $pEC_{50}$ within each block. The teal annotation marks 17 proteins that were THP-1 screen candidates in the same response direction. Sixteen were structurally scorable and are included in Figure 7a.

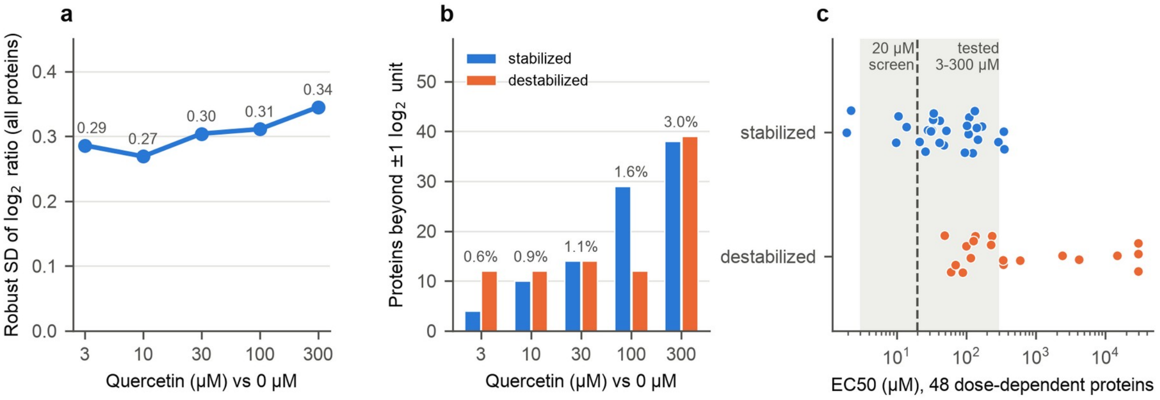


**Figure S16.** Proteome-wide variation across the THP-1 quercetin concentration series. a, Robust standard deviation of $\log_2$ ratios for 2,525 proteins at each concentration (1.4826 × median absolute deviation). Ratios were calculated relative to vehicle and centered on the median at each concentration. There was one sample per concentration. b, Proteins with centered $\log_2$ ratios below −1 (blue) or above +1 (orange). At 3, 10, 30, 100 and 300 µM, 16, 22, 28, 41 and 77 proteins, respectively, lay outside this range. Labels give the percentage of all quantified proteins. c, Fitted $EC_{50}$ values for the 48 dose-dependent proteins, grouped by response direction. Shading marks the tested range (3–300 µM). The dashed line marks the 20 µM screening concentration. Values above 300 µM are extrapolated.

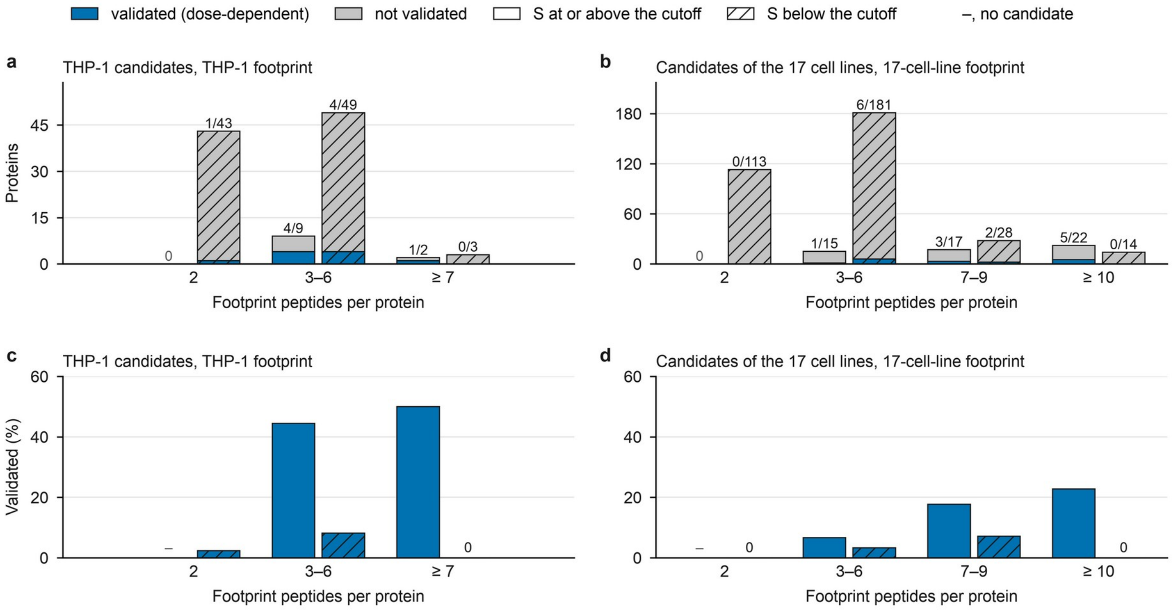


**Figure S17.** Independent dose support for quercetin stabilization candidates grouped by footprint size. a, b, Scorable stabilization candidates quantified in the independent THP-1 concentration series. Panel a uses THP-1 peptides alone for the 130 stabilization candidates in the fixed cohort of Figure 7a. Panel b uses pooled footprints for 457 candidates from any of the 17 lines. Groups on the horizontal axis indicate the number of footprint peptides. c, d, Percentage of each group with a dose response, using the THP-1 footprints in a (c) or the pooled footprints in b (d). Solid bars denote $S \geq 0.432$ and hatched bars $S < 0.432$. In a,b, blue segments mark dose-dependent proteins and gray segments other candidates. Labels give the number with dose support out of the group total. In c,d, a dash denotes an empty group and zero a group with no dose response. The 24 THP-1 and 67 pooled single-peptide footprints were all below cutoff and are omitted.

### Supporting Table

**Table S1.** Independent binding evidence for the regions of Figure 5a,d. Proteins in each region of the comparisons of Figure 5a (HeLa lysate, 2D-PELSA data) and Figure 5d (K562 lysate, HT-PELSA data) with staurosporine: the Pocket-TID list (vehicle versus 20 µM; Top-2 Fisher aggregation and $S$, cut at the first value with empirical FDR < 1%, separately for stabilization and destabilization), the published single-dose list and the published dose–response list, by the level of binding evidence that entered none of the three analyses: level 1, co-crystal structure with staurosporine (PDB entry in which a chain of the protein contacts the ligand); level 2, ChEMBL staurosporine binding record (pChEMBL) without such a structure; level 3, protein kinase (kinase list of the 2D-PELSA study, as in Figure 5 and 6) without either; level 4, none of these. Level 4 means that no record was found, not evidence against binding; the record sources are concentrated on protein kinases. All quantified proteins, every protein quantified in the comparison of vehicle and 20 µM samples. Per-protein data are given in Table S3 and Supplementary Data 2.

| Region | Proteins | Level 1: co-crystal | Level 2: ChEMBL | Level 3: kinase only | Level 4: no record | Levels 1–2 (%) |
|---|---|---|---|---|---|---|
| **2D-PELSA data, HeLa (Figure 5a)** | | | | | | |
| All three lists | 99 | 16 | 73 | 1 | 9 | 89.9 |
| Pocket-TID and dose–response | 7 | 0 | 1 | 0 | 6 | 14.3 |
| Pocket-TID and single-dose | 10 | 0 | 5 | 1 | 4 | 50.0 |
| Pocket-TID only | 0 | 0 | 0 | 0 | 0 | – |
| Single-dose and dose–response | 11 | 0 | 7 | 1 | 3 | 63.6 |
| Dose–response only | 6 | 0 | 2 | 1 | 3 | 33.3 |
| Single-dose only | 499 | 1 | 22 | 23 | 453 | 4.6 |
| All quantified proteins | 5,764 | 18 | 158 | 143 | 5,445 | 3.1 |
| **HT-PELSA data, K562 (Figure 5d)** | | | | | | |
| All three lists | 72 | 15 | 48 | 4 | 5 | 87.5 |
| Pocket-TID and dose–response | 17 | 0 | 11 | 1 | 5 | 64.7 |
| Pocket-TID and single-dose | 10 | 0 | 6 | 3 | 1 | 60.0 |
| Pocket-TID only | 27 | 1 | 10 | 2 | 14 | 40.7 |
| Single-dose and dose–response | 20 | 2 | 13 | 1 | 4 | 75.0 |
| Dose–response only | 51 | 0 | 9 | 1 | 41 | 17.6 |
| Single-dose only | 31 | 1 | 3 | 1 | 26 | 12.9 |
| All quantified proteins | 8,164 | 26 | 209 | 184 | 7,745 | 2.9 |

**Table S2.** Criteria not met by the proteins in only one of the two lists. Comparison of the Pocket-TID list with the published dose–response list of Figure 5a,d (the single-dose list is not considered). For proteins in the Pocket-TID list only, the dose–response criterion that was not met, evaluated with the published criteria on the published tables (2D-PELSA, Supplementary Data 1 of the 2D-PELSA study; HT-PELSA, Supplementary Dataset 2 of the HT-PELSA study); for proteins in the dose–response list only, the Pocket-TID step that was not passed. 2D-PELSA: LRP, ligand-responsive peptide ($P < 0.05$ and $|\log_2 \mathrm{FC}| > 0.3$ at 2 or 20 µM, and CurveCurator curve relevance score > 1.301); proteins with at least two LRPs, counted over both directions, were reported with a stabilized and/or destabilized segment. HT-PELSA: ratio criteria, ratio at 100 µM < 0.7 and at 20 µM < 1 (stabilization) or > 1.3 and > 1 (destabilization); a replicate is dose-dependent when the ratio criteria are met and $R^2 > 0.9$, and a peptide is stabilized (destabilized) when it is quantified in at least three of four replicates and dose-dependent in at least three; evaluated in the direction of the Pocket-TID call. Pocket-TID: Top-2 candidate, Benjamini–Hochberg-adjusted $P \leq 0.01$, mean $\log_2 \mathrm{FC}$ of the two combined peptides $< -0.5$ (stabilization) or $> +0.5$ (destabilization) and both peptides changing in that direction; a candidate is retained when $S$ reaches the cutoff of its direction (HeLa, 0.251 and 0.448; K562, 0.296 and 0.354); for each protein the step reported is the furthest reached in either direction. Levels 1–2, proteins with a staurosporine co-crystal structure or ChEMBL record (Table S1).

| Criterion not met | Proteins | Levels 1–2 | Proteins, by evidence level |
| --- | --- | --- | --- |
| **Pocket-TID list only, 2D-PELSA data, HeLa (n = 10): dose–response criterion not met** | | | |
| 1 LRP (≥ 2 required) | 7 | 4 | CDK7, MAP3K6, STK17A, STK17B, PI4K2B, BLVRB, PDCD11 |
| No LRP | 3 | 1 | CDK13, YBEY, CCNH |
| **Pocket-TID list only, HT-PELSA data, K562 (n = 37): dose–response criterion not met** | | | |
| Dose-dependent in 1–2 of 4 replicates (≥ 3 required) | 17 | 7 | GRK2, CDK8, CSNK2A2, CDK13, MATK, MAP4K2, CAMK2G, CDC7, PFKL, AK2, DCTPP1, DDX39B, PBDC1, PES1, TNPO3, SUPT6H, FHOD1 |
| Ratio criteria in ≤ 2 of 4 replicates | 15 | 7 | LATS1, PRKCI, PHKG2, MARK3, JAK2, PTK2B, MAP4K3, BUB1, GOT1, NDOR1, DPCD, IDH2, KAT2B, TMX2, DNPH1 |
| Ratio criteria met, $R^2 \leq 0.9$ | 5 | 3 | PIM1, ABL2, JAK1, PFKFB4, TRAP1 |
| **Dose–response list only, 2D-PELSA data, HeLa (n = 17): Pocket-TID step not passed** | | | |
| Top-2 candidate, S below the cutoff | 4 | 2 | CDK6, TAOK3, PRKAR1A, KIF23 |
| Top-2 candidate, no qualifying pocket | 1 | 0 | DNAJB1 |
| Not a Top-2 candidate | 12 | 7 | CIT, MAP4K2, MAPK1, MELK, MKNK1, OXSR1, PRKACB, RIPK1, ACACA, CAD, CROCC, NUP188 |
| **Dose–response list only, HT-PELSA data, K562 (n = 71): Pocket-TID step not passed** | | | |
| Top-2 candidate, S below the cutoff | 13 | 6 | CSNK1E, GSK3A, MAP2K3, MAPK9, PKN2, TNIK, AP2M1, ATP5F1B, CCNA2, GALE, NQO1, NSUN4, USP28 |
| Top-2 candidate, no qualifying pocket | 3 | 0 | KRT19, SRRM1, THRAP3 |
| Top-2 candidate, no structural model | 1 | 0 | DYNC1H1 |
| Not a Top-2 candidate | 53 | 17 | LYN, RPS6KB1, CDK4, CHUK, DSTYK, MAPK1, MAPK7, MINK1, MKNK1, PRKACA, PRKD2, RPS6KA3, RPS6KB2, STK3, STK38, TAOK3, TNK1, PIK3CB, RIPK1, ABCE1, ACACA, ADI1, CCDC175, CCNB2, CLPTM1, CYCS, DCAF7, EIF2B1, EIF2S3, EIF3B, EIF4A1, EIF4A3, GART, HAT1, HNRNPH2, IARS1, INTS12, KRT8, MARS1, NAP1L1, NSUN2, P4HB, POLD1, PRMT7, RBM34, RPL4, RPL5, RPS17, RPS29, SRSF10, SRSF3, U2AF2, USP8 |
| Fewer than two eligible peptides | 1 | 1 | PIM2 |

**Table S3.** Proteins in the Pocket-TID list or the dose–response list only, staurosporine data sets. Level, evidence level (Table S1); PDB, staurosporine co-crystal structures; pChEMBL, highest ChEMBL pChEMBL value for staurosporine. For proteins in the Pocket-TID list only, Pocket-TID gives $S$ and the direction of the call, and Original analysis the dose–response criterion not met; for proteins in the dose–response list only, Pocket-TID gives the step not passed (for candidates below the cutoff, $S$, its direction and the cutoff), and Original analysis the basis of the published call (LRPs and segments for 2D-PELSA; stabilized and destabilized peptides for HT-PELSA). Criteria and abbreviations as in Table S2. Within each section, proteins are ordered by evidence level and then by $S$ or name. †, shown in Figure S11a,c.

| Protein | Level | PDB | pChEMBL | Pocket-TID | Original analysis |
| --- | --- | --- | --- | --- | --- |
| **2D-PELSA data, HeLa: Pocket-TID list, not in the dose–response list (n = 10)** | | | | | |
| CDK7 | 2 | – | 7.35 | $S = 0.51$ (stabilization) | 1 LRP (stabilized; ≥ 2 required) |
| MAP3K6 | 2 | – | 7.04 | $S = 0.51$ (stabilization) | 1 LRP (stabilized; ≥ 2 required) |
| STK17A † | 2 | – | 7.85 | $S = 0.46$ (stabilization) | 1 LRP (stabilized; ≥ 2 required) |
| STK17B | 2 | – | 7.68 | $S = 0.40$ (stabilization) | 1 LRP (stabilized; ≥ 2 required) |
| CDK13 | 2 | – | 7.16 | $S = 0.39$ (stabilization) | No LRP; 2 peptides significant at 2/20 µM, curve relevance ≤ 1.301 |
| PI4K2B | 3 | – | – | $S = 0.41$ (stabilization) | 1 LRP (stabilized; ≥ 2 required) |
| BLVRB | 4 | – | – | $S = 0.40$ (stabilization) | 1 LRP (stabilized; ≥ 2 required) |
| PDCD11 | 4 | – | – | $S = 0.39$ (stabilization) | 1 LRP (stabilized; ≥ 2 required) |
| YBEY | 4 | – | – | $S = 0.34$ (stabilization) | No LRP; 2 peptides significant at 2/20 µM, curve relevance ≤ 1.301 |
| CCNH | 4 | – | – | $S = 0.31$ (stabilization) | No LRP; 2 peptides significant at 2/20 µM, curve relevance ≤ 1.301 |
| **2D-PELSA data, HeLa: dose–response list, not in the Pocket-TID list (n = 17)** | | | | | |

| Protein | Level | PDB | pChEMBL | Pocket-TID | Original analysis |
| --- | --- | --- | --- | --- | --- |
| CDK6 | 2 | – | 6.40 | $S$ = 0.08 (destabilization; cutoff 0.448) | Reported; 3 LRPs (0 stabilized, 3 destabilized); destabilized segment |
| CIT | 2 | – | 6.47 | Not a Top-2 candidate (stabilization: BH-adjusted $P$ 0.011 (≤ 0.01 required)) | Reported; 2 LRPs (2 stabilized, 0 destabilized); stabilized segment |
| MAP4K2 | 2 | – | 9.32 | Not a Top-2 candidate (stabilization: mean $\log_2$FC −0.37 (< −0.5 required)) | Reported; 2 LRPs (1 stabilized, 1 destabilized); stabilized and destabilized segments |
| MAPK1 | 2 | – | 8.60 | Not a Top-2 candidate (stabilization: mean $\log_2$FC +0.36 (< −0.5 required); 1 of 2 peptides decreased (2 required)) | Reported; 2 LRPs (1 stabilized, 1 destabilized); stabilized and destabilized segments |
| MELK | 2 | – | 9.27 | Not a Top-2 candidate (stabilization: BH-adjusted $P$ 0.013 (≤ 0.01 required)) | Reported; 2 LRPs (2 stabilized, 0 destabilized); stabilized segment |
| MKNK1 | 2 | – | 7.36 | Not a Top-2 candidate (stabilization: mean $\log_2$FC +0.01 (< −0.5 required); 1 of 2 peptides decreased (2 required)) | Reported; 4 LRPs (3 stabilized, 1 destabilized); stabilized and destabilized segments |
| OXSR1 | 2 | – | 7.32 | Not a Top-2 candidate (stabilization: mean $\log_2$FC −0.45 (< −0.5 required)) | Reported; 9 LRPs (9 stabilized, 0 destabilized); stabilized segment |
| PRKACB | 2 | – | 9.22 | Not a Top-2 candidate (destabilization: mean $\log_2$FC −0.20 (> +0.5 required); 1 of 2 peptides increased (2 required)) | Reported; 2 LRPs (0 stabilized, 2 destabilized); destabilized segment |
| TAOK3 | 2 | – | 9.66 | $S$ = 0.16 (stabilization; cutoff 0.251) | Reported; 2 LRPs (2 stabilized, 0 destabilized); stabilized segment |
| PRKAR1A | 3 | – | – | $S$ = 0.23 (destabilization; cutoff 0.448) | Reported; 10 LRPs (0 stabilized, 10 destabilized); destabilized segment |
| RIPK1 | 3 | – | – | Not a Top-2 candidate (stabilization: mean $\log_2$FC −0.32 (< −0.5 required)) | Reported; 2 LRPs (2 stabilized, 0 destabilized); stabilized segment |
| ACACA | 4 | – | – | Not a Top-2 candidate (stabilization: mean $\log_2$FC −0.28 (< −0.5 required); 1 of 2 peptides decreased (2 required)) | Reported; 2 LRPs (1 stabilized, 1 destabilized); stabilized and destabilized segments |
| CAD | 4 | – | – | Not a Top-2 candidate (stabilization: mean $\log_2$FC −0.46 (< −0.5 required)) | Reported; 5 LRPs (5 stabilized, 0 destabilized); stabilized segment |
| CROCC | 4 | – | – | Not a Top-2 candidate (stabilization: BH-adjusted $P$ 0.026 (≤ 0.01 required)) | Reported; 2 LRPs (2 stabilized, 0 destabilized); stabilized segment |
| DNAJB1 | 4 | – | – | Top-2 candidate (destabilization); no qualifying pocket | Reported; 2 LRPs (0 stabilized, 2 destabilized); destabilized segment |
| KIF23 | 4 | – | – | $S$ = 0.32 (destabilization; cutoff 0.448) | Reported; 2 LRPs (0 stabilized, 2 destabilized); destabilized segment |
| NUP188 | 4 | – | – | Not a Top-2 candidate (destabilization: mean $\log_2$FC +0.40 (> +0.5 required)) | Reported; 5 LRPs (0 stabilized, 5 destabilized); destabilized segment |
| **HT-PELSA data, K562: Pocket-TID list, not in the dose–response list (n = 37)** | | | | | |
| PIM1 | 1 | 1YHS | 8.85 | $S$ = 0.35 (stabilization) | Ratio criteria (stabilization) in 3 of 4 replicates; $R^2$ ≤ 0.9 |
| GRK2 | 2 | – | 6.06 | $S$ = 0.50 (stabilization) | Stabilized in 2 of 4 replicates (≥ 3 required) |
| LATS1 † | 2 | – | 7.89 | $S$ = 0.50 (stabilization) | Ratio criteria (stabilization) in 2 of 4 replicates (≥ 3 required) |
| CDK8 | 2 | – | 6.29 | $S$ = 0.40 (stabilization) | Stabilized in 2 of 4 replicates (≥ 3 required) |
| CSNK2A2 | 2 | – | 8.19 | $S$ = 0.39 (stabilization) | Stabilized in 1 of 4 replicates (≥ 3 required) |
| PRKCI | 2 | – | 7.78 | $S$ = 0.39 (stabilization) | Ratio criteria (stabilization) in 1 of 4 replicates (≥ 3 required) |

| Protein | Level | PDB | pChEMBL | Pocket-TID | Original analysis |
|---|---|---|---|---|---|
| CDK13 | 2 | – | 7.16 | $S = 0.37$ (stabilization) | Stabilized in 2 of 4 replicates (≥ 3 required) |
| MATK | 2 | – | 6.58 | $S = 0.37$ (stabilization) | Stabilized in 2 of 4 replicates (≥ 3 required) |
| PHKG2 | 2 | – | 9.85 | $S = 0.36$ (stabilization) | Ratio criteria (stabilization) in 0 of 4 replicates (≥ 3 required) |
| MARK3 | 2 | – | 9.53 | $S = 0.35$ (stabilization) | Ratio criteria (stabilization) in 2 of 4 replicates (≥ 3 required) |
| JAK2 | 2 | – | 9.94 | $S = 0.33$ (stabilization) | Ratio criteria (stabilization) in 1 of 4 replicates (≥ 3 required) |
| ABL2 | 2 | – | 8.19 | $S = 0.33$ (stabilization) | Ratio criteria (stabilization) in 3 of 4 replicates; $R^2 \leq 0.9$ |
| MAP4K2 | 2 | – | 9.32 | $S = 0.31$ (stabilization) | Stabilized in 2 of 4 replicates (≥ 3 required) |
| CAMK2G | 2 | – | 9.44 | $S = 0.31$ (stabilization) | Stabilized in 1 of 4 replicates (≥ 3 required) |
| JAK1 | 2 | – | 9.23 | $S = 0.31$ (stabilization) | Ratio criteria (stabilization) in 3 of 4 replicates; $R^2 \leq 0.9$ |
| PTK2B | 2 | – | 8.46 | $S = 0.31$ (stabilization) | Ratio criteria (stabilization) in 2 of 4 replicates (≥ 3 required) |
| MAP4K3 | 2 | – | 10.08 | $S = 0.30$ (stabilization) | Ratio criteria (stabilization) in 1 of 4 replicates (≥ 3 required) |
| CDC7 | 3 | – | – | $S = 0.48$ (stabilization) | Stabilized in 2 of 4 replicates (≥ 3 required) |
| PFKL | 3 | – | – | $S = 0.37$ (stabilization) | Stabilized in 1 of 4 replicates (≥ 3 required) |
| BUB1 | 3 | – | – | $S = 0.35$ (stabilization) | Ratio criteria (stabilization) in 2 of 4 replicates (≥ 3 required) |
| PFKFB4 | 3 | – | – | $S = 0.33$ (stabilization) | Ratio criteria (stabilization) in 3 of 4 replicates; $R^2 \leq 0.9$ |
| AK2 | 3 | – | – | $S = 0.32$ (stabilization) | Stabilized in 1 of 4 replicates (≥ 3 required) |
| DCTPP1 | 4 | – | – | $S = 0.48$ (stabilization) | Stabilized in 2 of 4 replicates (≥ 3 required) |
| GOT1 | 4 | – | – | $S = 0.43$ (destabilization) | Ratio criteria (destabilization) in 2 of 4 replicates (≥ 3 required) |
| NDOR1 | 4 | – | – | $S = 0.40$ (destabilization) | Ratio criteria (destabilization) in 0 of 4 replicates (≥ 3 required) |
| DDX39B | 4 | – | – | $S = 0.39$ (stabilization) | Stabilized in 1 of 4 replicates (≥ 3 required) |
| PBDC1 | 4 | – | – | $S = 0.38$ (stabilization) | Stabilized in 2 of 4 replicates (≥ 3 required) |
| DPCD | 4 | – | – | $S = 0.35$ (stabilization) | Ratio criteria (stabilization) in 1 of 4 replicates (≥ 3 required) |
| PES1 | 4 | – | – | $S = 0.35$ (stabilization) | Stabilized in 1 of 4 replicates (≥ 3 required) |
| IDH2 | 4 | – | – | $S = 0.34$ (stabilization) | Ratio criteria (stabilization) in 2 of 4 replicates (≥ 3 required) |
| KAT2B | 4 | – | – | $S = 0.33$ (stabilization) | Ratio criteria (stabilization) in 2 of 4 replicates (≥ 3 required) |
| TNPO3 | 4 | – | – | $S = 0.33$ (stabilization) | Stabilized in 2 of 4 replicates (≥ 3 required) |
| SUPT6H | 4 | – | – | $S = 0.32$ (stabilization) | Stabilized in 1 of 4 replicates (≥ 3 required) |
| FHOD1 | 4 | – | – | $S = 0.32$ (stabilization) | Stabilized in 1 of 4 replicates (≥ 3 required) |
| TMX2 | 4 | – | – | $S = 0.31$ (stabilization) | Ratio criteria (stabilization) in 1 of 4 replicates (≥ 3 required) |
| TRAP1 | 4 | – | – | $S = 0.30$ (stabilization) | Ratio criteria (stabilization) in 3 of 4 replicates; $R^2 \leq 0.9$ |
| DNPH1 | 4 | – | – | $S = 0.30$ (stabilization) | Ratio criteria (stabilization) in 1 of 4 replicates (≥ 3 required) |
| **HT-PELSA data, K562: dose–response list, not in the Pocket-TID list (n = 71)** | | | | | |
| LYN | 1 | 3A4O | 9.32 | Not a Top-2 candidate (stabilization: mean $\log_2$FC −0.12 (< −0.5 required); 1 of 2 peptides decreased (2 required)) | Reported; 1 stabilized peptide |
| RPS6KB1 | 1 | 3A60<br>3A61<br>3A62<br>4RLO | 9.37 | Not a Top-2 candidate (stabilization: mean $\log_2$FC −0.30 (< −0.5 required); 1 of 2 peptides decreased (2 required)) | Reported; 5 stabilized peptides and 1 destabilized peptide |

| Protein | Level | PDB | pChEMBL | Pocket-TID | Original analysis |
| --- | --- | --- | --- | --- | --- |
| CDK4 | 2 | – | 7.70 | Not a Top-2 candidate (destabilization: mean $\log_2$FC +0.40 (> +0.5 required)) | Reported; 1 destabilized peptide |
| CHUK | 2 | – | 8.24 | Not a Top-2 candidate (stabilization: mean $\log_2$FC −0.35 (< −0.5 required)) | Reported; 1 stabilized peptide |
| CSNK1E | 2 | – | 7.14 | $S$ = 0.26 (stabilization; cutoff 0.296) | Reported; 5 stabilized peptides |
| DSTYK | 2 | – | 7.96 | Not a Top-2 candidate (stabilization: mean $\log_2$FC +0.05 (< −0.5 required); 1 of 2 peptides decreased (2 required)) | Reported; 1 stabilized peptide |
| GSK3A | 2 | – | 8.96 | $S$ = 0.21 (stabilization; cutoff 0.296) | Reported; 1 stabilized peptide |
| MAP2K3 | 2 | – | 8.60 | $S$ = 0.21 (stabilization; cutoff 0.296) | Reported; 1 stabilized peptide |
| MAPK1 | 2 | – | 8.60 | Not a Top-2 candidate (stabilization: mean $\log_2$FC −0.08 (< −0.5 required); 1 of 2 peptides decreased (2 required)) | Reported; 1 stabilized peptide |
| MAPK7 | 2 | – | 6.92 | Not a Top-2 candidate (stabilization: BH-adjusted $P$ 0.024 (≤ 0.01 required)) | Reported; 1 stabilized peptide |
| MAPK9 | 2 | – | 6.42 | $S$ = 0.11 (stabilization; cutoff 0.296) | Reported; 1 stabilized peptide |
| MINK1 | 2 | – | 9.63 | Not a Top-2 candidate (stabilization: mean $\log_2$FC −0.17 (< −0.5 required); 1 of 2 peptides decreased (2 required)) | Reported; 1 stabilized peptide |
| MKNK1 | 2 | – | 7.36 | Not a Top-2 candidate (destabilization: mean $\log_2$FC +0.09 (> +0.5 required); 1 of 2 peptides increased (2 required)) | Reported; 1 destabilized peptide |
| PIM2 | 2 | – | 8.72 | < 2 eligible peptides | Reported; 1 stabilized peptide |
| PKN2 | 2 | – | 8.71 | $S$ = 0.15 (stabilization; cutoff 0.296) | Reported; 1 stabilized peptide |
| PRKACA | 2 | – | 9.03 | Not a Top-2 candidate (destabilization: mean $\log_2$FC −0.43 (> +0.5 required); 1 of 2 peptides increased (2 required)) | Reported; 4 destabilized peptides |
| PRKD2 | 2 | – | 8.88 | Not a Top-2 candidate (stabilization: mean $\log_2$FC −0.14 (< −0.5 required); 1 of 2 peptides decreased (2 required)) | Reported; 2 stabilized peptides and 2 destabilized peptides |
| RPS6KA3 | 2 | – | 10.10 | Not a Top-2 candidate (stabilization: mean $\log_2$FC −0.13 (< −0.5 required); 1 of 2 peptides decreased (2 required)) | Reported; 6 stabilized peptides and 4 destabilized peptides |
| RPS6KB2 | 2 | – | 9.14 | Not a Top-2 candidate (stabilization: mean $\log_2$FC −0.40 (< −0.5 required)) | Reported; 2 stabilized peptides |
| STK3 | 2 | – | 9.74 | Not a Top-2 candidate (stabilization: 1 of 2 peptides decreased (2 required)) | Reported; 1 stabilized peptide |
| STK38 | 2 | – | 9.23 | Not a Top-2 candidate (stabilization: 1 of 2 peptides decreased (2 required)) | Reported; 1 stabilized peptide |
| TAOK3 | 2 | – | 9.66 | Not a Top-2 candidate (stabilization: 1 of 2 peptides decreased (2 required)) | Reported; 1 stabilized peptide and 1 destabilized peptide |
| TNIK | 2 | – | 9.50 | $S$ = 0.28 (stabilization; cutoff 0.296) | Reported; 1 stabilized peptide |

| Protein | Level | PDB | pChEMBL | Pocket-TID | Original analysis |
| --- | --- | --- | --- | --- | --- |
| TNK1 | 2 | – | 9.23 | Not a Top-2 candidate (stabilization: 1 of 2 peptides decreased (2 required)) | Reported; 1 stabilized peptide |
| PIK3CB | 3 | – | – | Not a Top-2 candidate (stabilization: mean $\log_2$FC −0.36 (< −0.5 required)) | Reported; 2 stabilized peptides |
| RIPK1 | 3 | – | – | Not a Top-2 candidate (stabilization: mean $\log_2$FC +0.14 (< −0.5 required); 1 of 2 peptides decreased (2 required)) | Reported; 5 stabilized peptides and 1 destabilized peptide |
| ABCE1 | 4 | – | – | Not a Top-2 candidate (destabilization: mean $\log_2$FC +0.14 (> +0.5 required)) | Reported; 1 destabilized peptide |
| ACACA | 4 | – | – | Not a Top-2 candidate (destabilization: mean $\log_2$FC −0.04 (> +0.5 required); 1 of 2 peptides increased (2 required)) | Reported; 3 destabilized peptides |
| ADI1 | 4 | – | – | Not a Top-2 candidate (destabilization: BH-adjusted $P$ 0.097 (≤ 0.01 required)) | Reported; 1 destabilized peptide |
| AP2M1 | 4 | – | – | $S$ = 0.24 (destabilization; cutoff 0.354) | Reported; 2 destabilized peptides |
| ATP5F1B | 4 | – | – | $S$ = 0.23 (destabilization; cutoff 0.354) | Reported; 2 destabilized peptides |
| CCDC175 | 4 | – | – | Not a Top-2 candidate (stabilization: mean $\log_2$FC −0.34 (< −0.5 required)) | Reported; 1 stabilized peptide |
| CCNA2 | 4 | – | – | $S$ = 0.25 (stabilization; cutoff 0.296) | Reported; 1 stabilized peptide |
| CCNB2 | 4 | – | – | Not a Top-2 candidate (stabilization: 1 of 2 peptides decreased (2 required)) | Reported; 1 stabilized peptide |
| CLPTM1 | 4 | – | – | Not a Top-2 candidate (stabilization: BH-adjusted $P$ 0.012 (≤ 0.01 required); 1 of 2 peptides decreased (2 required)) | Reported; 1 stabilized peptide |
| CYCS | 4 | – | – | Not a Top-2 candidate (destabilization: BH-adjusted $P$ 0.05 (≤ 0.01 required)) | Reported; 1 destabilized peptide |
| DCAF7 | 4 | – | – | Not a Top-2 candidate (destabilization: mean $\log_2$FC +0.33 (> +0.5 required)) | Reported; 1 destabilized peptide |
| DYNC1H1 | 4 | – | – | Top-2 candidate (stabilization); no structural model | Reported; 1 destabilized peptide |
| EIF2B1 | 4 | – | – | Not a Top-2 candidate (destabilization: mean $\log_2$FC +0.03 (> +0.5 required); 1 of 2 peptides increased (2 required)) | Reported; 1 destabilized peptide |
| EIF2S3 | 4 | – | – | Not a Top-2 candidate (destabilization: BH-adjusted $P$ 0.011 (≤ 0.01 required); mean $\log_2$FC −0.43 (> +0.5 required); 1 of 2 peptides increased (2 required)) | Reported; 1 destabilized peptide |
| EIF3B | 4 | – | – | Not a Top-2 candidate (destabilization: mean $\log_2$FC −0.46 (> +0.5 required); 0 of 2 peptides increased (2 required)) | Reported; 1 destabilized peptide |
| EIF4A1 | 4 | – | – | Not a Top-2 candidate (destabilization: mean $\log_2$FC −0.35 (> +0.5 required); 1 of 2 peptides increased (2 required)) | Reported; 2 destabilized peptides |

| Protein | Level | PDB | pChEMBL | Pocket-TID | Original analysis |
| --- | --- | --- | --- | --- | --- |
| EIF4A3 | 4 | – | – | Not a Top-2 candidate (destabilization: BH-adjusted $P$ 0.075 (≤ 0.01 required); mean $\log_2$FC +0.26 (> +0.5 required)) | Reported; 2 destabilized peptides |
| GALE | 4 | – | – | $S$ = 0.15 (destabilization; cutoff 0.354) | Reported; 1 destabilized peptide |
| GART | 4 | – | – | Not a Top-2 candidate (destabilization: mean $\log_2$FC +0.34 (> +0.5 required)) | Reported; 2 destabilized peptides |
| HAT1 | 4 | – | – | Not a Top-2 candidate (destabilization: BH-adjusted $P$ 0.059 (≤ 0.01 required); mean $\log_2$FC −0.41 (> +0.5 required); 0 of 2 peptides increased (2 required)) | Reported; 2 destabilized peptides |
| HNRNPH2 | 4 | – | – | Not a Top-2 candidate (destabilization: BH-adjusted $P$ 0.046 (≤ 0.01 required); mean $\log_2$FC −0.17 (> +0.5 required); 0 of 2 peptides increased (2 required)) | Reported; 1 destabilized peptide |
| IARS1 | 4 | – | – | Not a Top-2 candidate (destabilization: mean $\log_2$FC +0.29 (> +0.5 required)) | Reported; 1 destabilized peptide |
| INTS12 | 4 | – | – | Not a Top-2 candidate (destabilization: mean $\log_2$FC +0.40 (> +0.5 required); 1 of 2 peptides increased (2 required)) | Reported; 1 destabilized peptide |
| KRT19 | 4 | – | – | Top-2 candidate (destabilization); no qualifying pocket | Reported; 1 destabilized peptide |
| KRT8 | 4 | – | – | Not a Top-2 candidate (destabilization: mean $\log_2$FC +0.35 (> +0.5 required); 1 of 2 peptides increased (2 required)) | Reported; 1 destabilized peptide |
| MARS1 | 4 | – | – | Not a Top-2 candidate (destabilization: mean $\log_2$FC −0.11 (> +0.5 required); 1 of 2 peptides increased (2 required)) | Reported; 1 destabilized peptide |
| NAP1L1 | 4 | – | – | Not a Top-2 candidate (destabilization: BH-adjusted $P$ 0.023 (≤ 0.01 required); mean $\log_2$FC −0.17 (> +0.5 required); 0 of 2 peptides increased (2 required)) | Reported; 1 destabilized peptide |
| NQO1 | 4 | – | – | $S$ = 0.21 (destabilization; cutoff 0.354) | Reported; 2 destabilized peptides |
| NSUN2 | 4 | – | – | Not a Top-2 candidate (stabilization: mean $\log_2$FC −0.25 (< −0.5 required)) | Reported; 1 stabilized peptide |
| NSUN4 | 4 | – | – | $S$ = 0.26 (destabilization; cutoff 0.354) | Reported; 1 destabilized peptide |
| P4HB | 4 | – | – | Not a Top-2 candidate (destabilization: mean $\log_2$FC +0.26 (> +0.5 required)) | Reported; 5 destabilized peptides |
| POLD1 | 4 | – | – | Not a Top-2 candidate (destabilization: mean $\log_2$FC −0.29 (> +0.5 required); 0 of 2 peptides increased (2 required)) | Reported; 3 destabilized peptides |
| PRMT7 | 4 | – | – | Not a Top-2 candidate (destabilization: BH-adjusted $P$ 0.015 (≤ 0.01 required); mean $\log_2$FC +0.27 (> +0.5 required)) | Reported; 2 destabilized peptides |

| Protein | Level | PDB | pChEMBL | Pocket-TID | Original analysis |
| --- | --- | --- | --- | --- | --- |
| RBM34 | 4 | – | – | Not a Top-2 candidate (destabilization: mean $\log_2$FC +0.24 (> +0.5 required)) | Reported; 7 destabilized peptides |
| RPL4 | 4 | – | – | Not a Top-2 candidate (destabilization: mean $\log_2$FC +0.38 (> +0.5 required); 1 of 2 peptides increased (2 required)) | Reported; 1 destabilized peptide |
| RPL5 | 4 | – | – | Not a Top-2 candidate (destabilization: mean $\log_2$FC −0.46 (> +0.5 required); 1 of 2 peptides increased (2 required)) | Reported; 9 destabilized peptides |
| RPS17 | 4 | – | – | Not a Top-2 candidate (destabilization: BH-adjusted $P$ 0.033 (≤ 0.01 required); mean $\log_2$FC +0.45 (> +0.5 required)) | Reported; 1 destabilized peptide |
| RPS29 | 4 | – | – | Not a Top-2 candidate (destabilization: BH-adjusted $P$ 0.058 (≤ 0.01 required); mean $\log_2$FC +0.43 (> +0.5 required)) | Reported; 1 destabilized peptide |
| SRRM1 | 4 | – | – | Top-2 candidate (destabilization); no qualifying pocket | Reported; 1 destabilized peptide |
| SRSF10 | 4 | – | – | Not a Top-2 candidate (destabilization: mean $\log_2$FC +0.45 (> +0.5 required)) | Reported; 1 destabilized peptide |
| SRSF3 | 4 | – | – | Not a Top-2 candidate (destabilization: BH-adjusted $P$ 0.029 (≤ 0.01 required); 1 of 2 peptides increased (2 required)) | Reported; 1 destabilized peptide |
| THRAP3 | 4 | – | – | Top-2 candidate (destabilization); no qualifying pocket | Reported; 1 destabilized peptide |
| U2AF2 | 4 | – | – | Not a Top-2 candidate (destabilization: mean $\log_2$FC −0.61 (> +0.5 required); 1 of 2 peptides increased (2 required)) | Reported; 1 destabilized peptide |
| USP28 | 4 | – | – | $S$ = 0.21 (destabilization; cutoff 0.354) | Reported; 1 destabilized peptide |
| USP8 | 4 | – | – | Not a Top-2 candidate (destabilization: mean $\log_2$FC +0.46 (> +0.5 required); 1 of 2 peptides increased (2 required)) | Reported; 1 destabilized peptide |

**Table S4.** Stabilization candidates among the proteins reported as stabilized by quercetin in intact cells. Comparison of the 17-cell-line screen with the thermal proteome profiling study of Bai et al. (Eur. J. Med. Chem. 267, 116203; 2024), which reported 37 proteins stabilized by 100 µM quercetin in intact HEK293T cells. Of the 3,098 proteins quantified in both studies, 484 were structurally scorable candidates for stabilization in at least one of the 17 cell lines: 65 with $S$ at or above the stabilization cutoff (0.432; footprint of all 17 cell lines) and 419 below it. Five of the 65 and nine of the 419 were among the reported proteins (7.7% versus 2.1%; two-sided Fisher’s exact test, $P = 0.028$). Two further reported proteins were candidates without a qualifying pocket and are listed for completeness. Cell lines, number of cell lines in which the protein was a candidate for stabilization; $S$, score with the footprint of all 17 cell lines; ΔTm, melting temperature in control cells minus that in quercetin-treated cells as published (negative values, stabilized), mean and the three replicates. *, validated by further assays in that study.

| Protein | UniProt | Cell lines | $S$ | $\Delta T_m$, mean (°C) | $\Delta T_m$, replicates (°C) |
| --- | --- | --- | --- | --- | --- |
| **At or above the stabilization cutoff (5 of 65 scorable candidates)** | | | | | |
| CBR1* | P16152 | 15 | 0.772 | −7.50 | −6.08, −7.61, −8.81 |

| **Protein** | **UniProt** | **Cell lines** | ***S*** | **$\Delta T_m$, mean (°C)** | **$\Delta T_m$, replicates (°C)** |
| --- | --- | --- | --- | --- | --- |
| CRABP2 | P29373 | 6 | 0.683 | −1.13 | −0.57, −1.83, −0.99 |
| BLVRB | P30043 | 1 | 0.595 | −2.01 | −2.15, −1.83, −2.05 |
| GSK3A* | P49840 | 13 | 0.540 | −5.78 | −5.95, −9.32, −2.07 |
| CCT2 | P78371 | 4 | 0.444 | −0.52 | −0.04, −0.68, −0.85 |
| **Below the stabilization cutoff (9 of 419 scorable candidates)** | | | | | |
| BRD2 | P25440 | 1 | 0.391 | −0.58 | −0.41, −0.91, −0.43 |
| LRRC40 | Q9H9A6 | 2 | 0.387 | −2.54 | −1.47, −0.40, −5.76 |
| HSP90AA1 | P07900 | 3 | 0.315 | −0.43 | −0.59, −0.52, −0.17 |
| UBA1 | P22314 | 1 | 0.298 | −0.35 | −0.01, −0.71, −0.33 |
| BUB3 | O43684 | 1 | 0.285 | −0.71 | −0.12, −1.97, −0.03 |
| GMPS | P49915 | 1 | 0.269 | −0.54 | −1.21, −0.39, −0.01 |
| SRP72 | O76094 | 3 | 0.266 | −0.66 | −0.67, −1.29, −0.01 |
| FARSA | Q9Y285 | 1 | 0.146 | −1.23 | −0.24, −0.39, −3.06 |
| HDLBP | Q00341 | 2 | 0.017 | −0.62 | −0.07, −1.49, −0.28 |
| **Candidates without a qualifying pocket (not in the comparison)** | | | | | |
| EIF3F | O00303 | 1 | – | −1.17 | −0.57, −2.91, −0.03 |
| MRPL37 | Q9BZE1 | 3 | – | −0.75 | −0.08, −2.09, −0.08 |
